# Characterization of the Tumor Immune Microenvironment in the Subcutaneous MOC2 Model of Head and Neck Squamous Cell Carcinoma

**DOI:** 10.64898/2026.12.17.774897

**Authors:** Waleed M. Almutairi, Rashmi Bhaskara, Lionel Apetoh, Jiazhi Xu, Kent E. Williams, Tahereh Khani, Matthew L Scarpelli, Oluwaseyi M. Oderinde

## Abstract

**Background:** The subcutaneous MOC2 model is widely used in preclinical head and neck squamous cell carcinoma, but its growth kinetics, humane endpoints, and immune microenvironment have not been characterized concurrently in the same animals. We integrated these parameters to establish a baseline for designing and interpreting future treatment studies.

**Methods:** MOC2 cells (5 × 10⁵) were implanted subcutaneously in the flanks of 23 female C57BL/6 mice across three independent cohorts. Tumor volumes were measured at least twice weekly, and humane endpoint causes were recorded. Tumor-volume functions were evaluated using mixed-effects models, with model fit and estimation performance assessed using Akaike Information Criterion and cross-validation. Tumor-infiltrating immune cells were profiled by flow cytometry in 16 mice and compared between slow- and fast-growing tumors, defined by the cohort median growth rate, with correction across 31 immune parameters.

**Results:** All 23 mice developed tumors, with 78.3% having measurable tumors by days 10-14. An exponential model best described growth, with a doubling time of 5.1 days (95% CI, 4.3–6.2) and estimated times to 500, 1,000, and 2,000 mm³ of 22.8, 27.9, and 33.0 days; growth rates differed significantly between cohorts (p < 0.001). Ulceration accounted for 11 of 15 humane endpoints across an 11-fold range of tumor volumes (129.9–1,414.8 mm³), whereas three mice reached the 2,000 mm³ limit. Among tumor-infiltrating leukocytes, T-cell frequencies ranged from 1.59% to 80.4% of CD45.2⁺ cells. Nine of 31 immune parameters differed between slow- and fast-growing tumors after correction; the CD8⁺ effector score discriminated the groups with an AUC of 0.98.

**Conclusions:** MOC2 flank tumors engraft reliably and grow exponentially, but growth varies between experiments, and ulceration, rather than tumor volume, limits most studies. Lower T-cell effector-marker expression was associated with faster growth. These data provide a baseline for planning treatment studies, including enrollment criteria, study duration, and expected attrition.

## Introduction

Oral cavity squamous cell carcinoma accounts for nearly 50% of head and neck squamous cell carcinoma (HNSCC) cases [1]. Despite advances in diagnosis and treatment, the 5-year overall survival rate remains 69.5% [2]. While incidence rates are declining among men in most world regions, they are rising among women [3]. Treatment for oral cancer is complex and often associated with substantial, debilitating side effects that adversely affect patient quality of life. In addition, it imposes a significant economic burden and is among the most costly cancers to treat in the United States [4].

Preclinical models that reproduce key biological and immunological features of human head and neck cancer and other malignancies are crucial. Some of the earliest mouse models of head and neck cancer relied on xenografts, in which human tumor cells were inoculated into immunodeficient hosts; however, the rapid expansion of immuno-oncology research in HNSCC has underscored the need for syngeneic, immunocompetent mouse models [5]. Unlike xenograft models established in immunodeficient hosts, syngeneic models preserve an intact immune system and therefore enable investigation of dynamic tumor–immune interactions and therapeutic responses within a physiologically relevant microenvironment [6]. Among the available syngeneic HNSCC models, the mouse oral cancer (MOC) cell lines are widely used and well characterized. These cell lines were established from 7, 12-dimethylbenz(a) anthracene-induced oral squamous cell tumors in mice and have been used in numerous preclinical studies of oral cancer [5]. MOC2, in particular, is a murine HNSCC cell line derived from a floor-of-mouth squamous cell carcinoma. It closely recapitulates several features of aggressive, poorly immunogenic human HNSCC [7], including metastatic potential, relative resistance to immune checkpoint blockade and radiation therapy (RT) [6], reduced major histocompatibility complex class I expression, infiltration of FOXP3⁺ CD4⁺ regulatory T cells, and the presence of CD11b⁺/Gr-1⁺ myeloid-derived suppressor cells (MDSCs), indicative of an immunosuppressive tumor microenvironment (TME) [8]. These features make it a clinically relevant model for investigating treatment-resistant disease. As the composition and functional state of the TME are increasingly recognized as major determinants of treatment response, including response to RT, MOC2 provides a tractable platform for studying mechanisms of immune evasion, radioresistance, and therapeutic failure [6].

Before initiating treatment or imaging studies, the baseline behavior of a tumor model should be established under the institution-specific experimental conditions in which it will be used. Tumor take rate, growth kinetics, survival, and immune-cell infiltration may vary according to inoculum size, cell handling, implantation technique, mouse sex and age, and local husbandry practices. Such variability can affect treatment timing and complicate interpretation of therapeutic, imaging, and immunologic endpoints. Baseline immune characterization is particularly relevant because immunosuppressive infiltrates, including regulatory T cells and MDSCs, are associated with poor prognosis in HNSCC, whereas cytotoxic T-cell and natural killer cell infiltration are associated with more favorable outcomes [9,10].

Although MOC2 is widely used in radiobiology and immuno-oncology research, integrated characterization of tumor establishment, longitudinal growth, survival, and immune-cell infiltration at specific inoculum sizes remains limited. Published studies have used different MOC2 inocula, most commonly inocula of 1 × 10⁵ and 1 × 10⁶ cells [8,11], but the relationship between inoculated cell number and tumor establishment, growth kinetics, survival, and immune-cell composition has not been consistently defined. Therefore, we aimed to characterize tumor establishment, longitudinal growth kinetics, survival, and immune-cell infiltration in a flank MOC2 model established with an intermediate inoculum size of 5 × 10⁵ cells. These data were generated to define an appropriate treatment-initiation window and inform the design of subsequent imaging, RT, and immunotherapy studies.

## Methods

### Cell line and culture

MOC2 was purchased from Sigma-Aldrich (St. Louis, MO) and cultured in Iscove’s Modified Dulbecco’s Medium (IMDM) supplemented with 5% Fetal Bovine Serum, 1% Penicillin-Streptomycin, Epidermal Growth Factor (5 ng/ml), Insulin (5 ng/ml), and Hydrocortisone (400 ng/ml). The cells were maintained in T-75 culture flasks (Corning, 430641U) in a humidified incubator at 37°C and 5% CO₂. Once the cells reached 80-85% confluence, they were detached using 0.25% trypsin and used for tumor inoculation. To prepare the cell suspension for inoculation, the cells were centrifuged and resuspended in phosphate-buffered saline (PBS, Corning, 21-040-CV) twice, then counted on a hemocytometer, diluted with PBS to obtain the proper concentration, and placed on ice for injection.

### Animal model

All animal procedures were approved by the Institutional Animal Care and Use Committees of Indiana University (protocol #25108) and Purdue University (protocol #2203002258) and were conducted in accordance with the National Institutes of Health guidelines. Twenty-three female C57BL/6 mice (6 weeks of age) at the time of tumor induction were purchased from The Jackson Laboratory (Bar Harbor, ME). Animals were housed under standard conditions with a 12-hour light/dark cycle and ad libitum access to food and water. Female mice were selected because the MOC2 cell line was originally derived from female C57BL/6 mice, as documented in the Cellosaurus database [12], to maintain biological consistency with the source tumor characteristics and minimize confounding variables arising from sex-based hormonal and immunological differences.

### Subcutaneous tumor implantation

The overall study workflow, from tumor implantation through serial caliper measurement to tumor harvest, is summarized in **(Fig 1A)**. MOC2 cells (RRID:CVCL_ZD33; 5 × 10⁵ cells suspended in 100 µL PBS) were injected subcutaneously into the right flank using a 27-gauge needle. Based on prior studies using subcutaneous flank inoculation doses [11,13–17], an intermediate dose of 5 × 10⁵ cells was selected for the present study.

**Fig 1.**
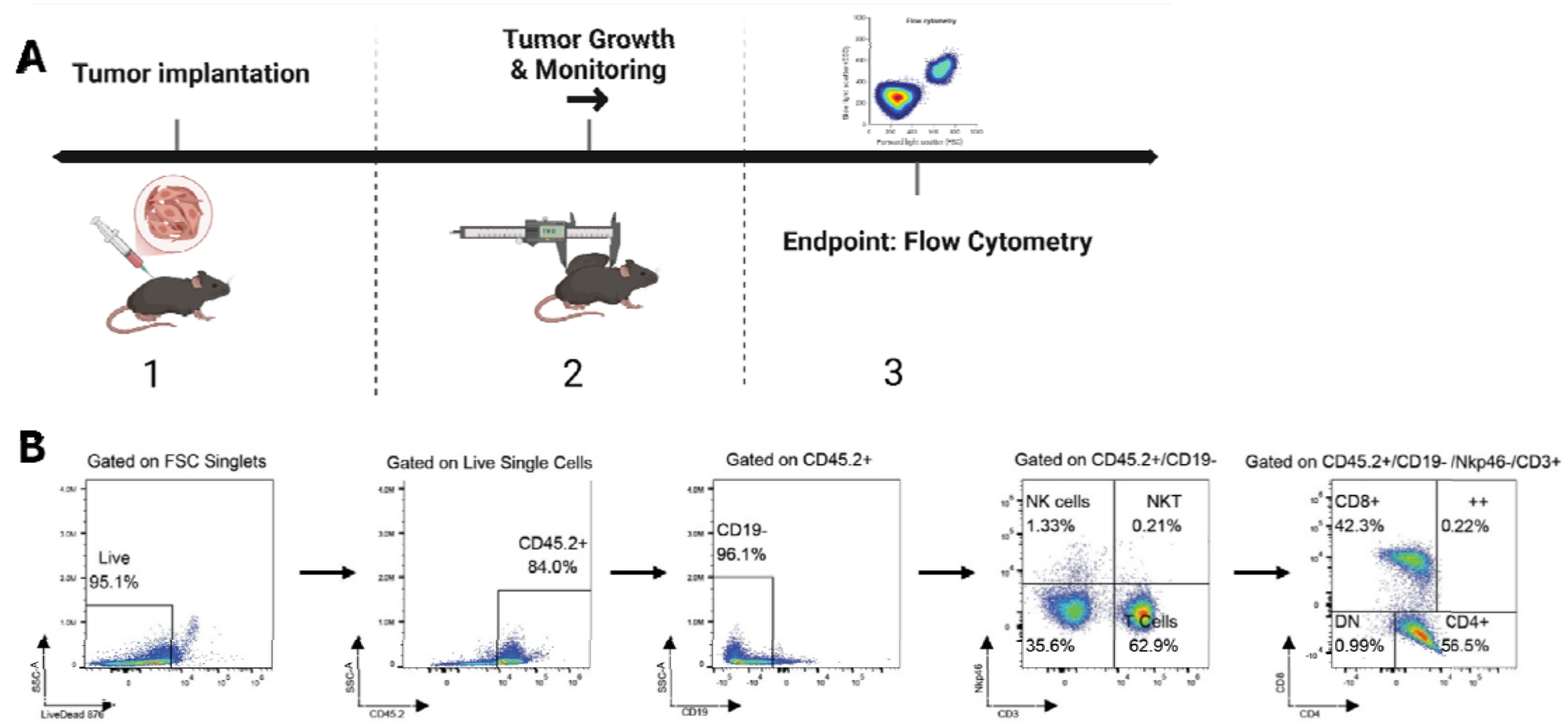
Study design and flow cytometry gating strategy. **(A)** MOC2 study timeline. C57BL/6 mice were implanted with MOC2 tumor cells on Day 0 and monitored with serial caliper measurements during the tumor growth phase. Group 1 mice were sacrificed upon reaching a humane endpoint or the predefined study endpoint, whichever came first; Group 2 and Group 3 mice were sacrificed on Days 24 and 36, respectively. Tumors were collected for flow cytometry. **(B)** Flow cytometry gating strategy. Representative gating from one MOC2 tumor is shown, following the sequence described earlier. Numbers indicate the percentage of the parent population.

### Tumor volume measurements and follow-up

Tumor development was monitored by palpation, followed by serial digital caliper measurements once tumors became measurable. Tumor volumes were measured at least twice a week and were determined by measuring two perpendicular diameters using the formula (L × W) × √(L × W) × (π/6) mm³, as described by Levi *et al.* [18]. Mice that did not reach a humane endpoint were followed until the planned sacrifice day for their cohort; mice reaching a predefined humane endpoint were euthanized at that point instead. Humane endpoints were defined in accordance with IACUC guidelines and included tumor volume exceeding 2,000 mm³, tumor ulceration or necrosis, body weight loss greater than 20% from baseline, or signs of severe clinical distress, including abnormal posture. Tumor ulceration was defined as breakdown of the skin overlying the tumor associated with superficial tissue necrosis, with or without discharge [19]. Mice were examined for ulceration by visual inspection 2-3 times per week by trained research staff. All mice were euthanized by CO₂ inhalation followed by cervical dislocation. Mice reaching the tumor-volume endpoint were assigned the day on which the measurement exceeding 2,000 mm³ was obtained; because tumors were measured twice weekly, the threshold may have been crossed between measurements. Mice found dead were recorded as events on the day of discovery.

The last routine tumor measurement was performed on Day 25 in Group 1, Day 22 in Group 2, and Day 36 in Group 3, and surviving mice were electively sacrificed on Days 38, 24, and 36, respectively. For survival analyses, mice that did not reach a humane endpoint were censored on the last day they were confirmed to be endpoint-free (Days 33, 24, and 36, respectively). In Group 1, this was the day on which mouse 6 was measured individually and found to have reached the tumor-volume endpoint, while the remaining mice were confirmed to be free of humane endpoints. In Groups 2 and 3, the censoring day was the day of elective sacrifice.

### Mathematical modeling of tumor volume over time

Longitudinal tumor volume measurements were analyzed using linear mixed-effects regression, incorporating a random intercept and a random slope for time for each mouse. Three models were evaluated to describe tumor volume as a function of time: quadratic, exponential, and log-quadratic. These models, motivated by previously established approaches to modeling experimental tumor growth [20–22], are expressed as follows:

**Quadratic model:** *V_ij_* = (*β*_0_ + *b*_0*i*_) + (*β*_1_ + *b*_1*i*_)(*t_ij_* − 20) + *β*_2_(*t_ij_* − 20)^2^ + *ε_ij_*

**Exponential model:** ln *V_ij_* = (*β*_0_ + *b*_0*i*_) + (*β*_1_ + *b*_1*i*_)(*t_ij_* − 20) + *ε_ij_*

**Log-quadratic model:** ln *V_ij_* = (*β*_0_ + *b*_0*i*_) + (*β*_1_ + *b*_1*i*_)(*t_ij_* − 20) + *β*_2_(*t_ij_* − 20)^2^ + *ε_ij_*

where *V_ij_* represents the tumor volume (mm³) of mouse (i) at measurement (j) and *t_ij_* is the corresponding day after implantation. The coefficients *β*_0_, *β*_1_*β*_1_, and *β*_2_ represent the fixed intercept, linear time effect, and quadratic time effect, respectively. The mouse-specific random intercept *b*_0_*_i_* and random slope *b*_1_*_i_* account for individual differences in tumor growth trajectories, while *ε_ij_* represents residual error.

Models were fitted by maximum likelihood using 94 positive tumor-volume measurements from 22 mice, with time centered at Day 20. Model fit was compared using the Akaike Information Criterion (AIC), with likelihoods evaluated on the tumor-volume scale, and leave-one-mouse-out cross-validation. In cross-validation, each model was refitted using all mice except one, and its population-level curve was used to estimate tumor volumes for the excluded mouse. The tumor volumes estimated by the models were evaluated using the cross-validated median absolute error on the original tumor-volume scale (mm³) and root mean squared error (RMSE) on the natural logarithmic scale.

### Tumor-infiltrating lymphocyte isolation and flow cytometry

In Group 1, tumors were collected for flow cytometry from all mice, whether they were removed early at a humane endpoint or remained on study until the planned terminal day. In Groups 2 and 3, flow cytometry was performed only on tumors from mice that remained on study until the planned terminal day (Days 24 and 36, respectively); tumors from mice removed earlier at a humane endpoint were not profiled. Tumors were removed and cut into 2-4 mm pieces in Dulbecco’s modified Eagle medium (DMEM) containing the enzymes included in the mouse tumor dissociation kit (130-096-730, Miltenyi Biotec, Auburn, CA). Samples were dissociated according to the manufacturer’s recommendations using a Miltenyi GentleMACS Dissociator (Miltenyi Biotec, Auburn, CA). A single-cell suspension was obtained by straining the samples through 70 um filters and washing with DMEM. Tumor-infiltrating leukocytes (TILs) were magnetically separated using CD45 (TIL) MicroBeads (130-110-618, Miltenyi Biotec, Auburn, CA). Cells were resuspended in PBS and counted before staining. Because C57BL/6 mice carry the CD45.2 allotype [23], CD45.2 was used to identify total tumor-infiltrating leukocytes within the enriched suspension, and all immune populations are reported as percentages of live CD45.2⁺ cells unless otherwise stated. Magnetic enrichment used a pan-CD45 reagent, whereas CD45.2 staining was used for allotype-specific identification of leukocytes at the analysis stage.

Staining was performed on 1x10^6^ live cells. After a 15-minute room-temperature incubation with viability dye, cells were washed and resuspended in surface cocktail for 30 minutes at 4°C. Cells were then washed and permeabilized/fixed prior to intracellular staining. To obtain proper staining of cytoplasmic and nuclear markers, we followed the “dishsoap protocol” [24]. A full list of the 17 antibodies used (13 surface and 4 intracellular), along with their concentrations, can be found in **Table 1**. The gating strategy used to identify immune cell populations is shown in (**Fig 1B**). Within the CD45.2⁺CD19⁻ compartment, natural killer (NK) cells (CD3⁻NKp46⁺), natural killer T (NKT) cells (CD3⁺NKp46⁺), and T cells (CD3⁺NKp46⁻) were quantified, and T cells were subdivided into CD4⁺, CD8⁺, double-negative, and double-positive populations. CD4⁺ and CD8⁺ T cells were each assessed for differentiation state, defined by CD44 and CD62L as naïve, central memory, and effector memory; for inhibitory receptor expression, measured as the frequency of cells positive for programmed cell death protein 1 (PD-1) and T-cell immunoglobulin and mucin domain-containing protein 3 (Tim-3), reported as PD-1⁺Tim-3⁻, PD-1⁺Tim-3⁺, and Tim-3⁺ populations; and for cytotoxic effector molecule expression, measured as the frequency of interferon gamma (IFN-γ⁺), granzyme B⁺, and perforin⁺ cells. Regulatory T cells were defined within the CD4⁺ gate as CD25hi, and FoxP3 expression was assessed within this population. Frequencies of all populations are reported as a percentage of the parent gate, with frequencies relative to CD45.2⁺ leukocytes and to total T cells also recorded for each subset.

**Table 1.** Flow cytometry panel for surface and intracellular staining of tumor-infiltrating leukocytes.

| **NO.** | **Target** | **Fluorophore** | **Clone** | **Company** | **Catalog Number** | **Amount per sample (ug)** |
|---|---|---|---|---|---|---|
| 1 | CD3 | PE/Dazzle594 | KT3 | BioLegend | 155620 | 1 |
| 2 | CD4 | PerCP | RM4-5 | BioLegend | 100586 | 0.1 |
| 3 | CD8 | PB | 53-6.7 | BioLegend | 100725 | 0.125 |
| 4 | CD19 | APC | 6D5 | BioLegend | 115512 | 0.025 |
| 5 | CD25 | APC-Fire 750 | 3C7 | BioLegend | 101922 | 0.25 |
| 6 | CD44 | BV750 | IM7 | BioLegend | 103079 | 0.05 |
| 7 | CD45.2 | SB550 | 104 | BioLegend | 109862 | 0.25 |
| 8 | CD62L | BV605 | MEL-14 | BioLegend | 104438 | 0.5 |
| 9 | CD127 | AF647 | A7R34 | BioLegend | 135020 | 0.2 |
| 10 | CD163 | APC-Fire 810 | S15049I | BioLegend | 155322 | 1 |
| 11 | CD279 (PD-1) | KB520 | RMP1-30 | BioLegend | 109130 | 0.5 |
| 12 | CD335 (NKp46) | PE/Cy7 | 29A1.4 | BioLegend | 137618 | 0.5 |
| 13 | CD366 (Tim-3) | BV421 | RMT3-23 | BioLegend | 119723 | 0.125 |
| 14 | LIVE/DEAD NIR876 |  |  | ThermoFisher | L34982 |  |
| 15 | Brilliant Stain Buffer Plus |  |  | BD Biosciences | 566385 |  |
| 16 | FACS (0.2% BSA in PBS) |  |  |  |  |  |
| **Intracellular Cocktail** |  |  |  |  |  |  |
| 17 | FoxP3 | AF700 | MF-14 | BioLegend | 126422 | 2.5 |
| 18 | Granzyme B | BV785 | QA18A28 | BioLegend | 396438 | 1 |
| 19 | IFN-γ<sup>+</sup> | BV711 | XMG1.2 | BioLegend | 505836 | 1 |
| 20 | Perforin | PE | S16009A | BioLegend | 154306 | 1 |
| 21 | Brilliant Stain Buffer Plus |  |  | BD Biosciences | 566385 |  |
| 22 | FACS (0.2% BSA in PBS) |  |  |  |  |  |

Immunophenotyping was performed at a single terminal time point for each mouse, at tumor collection; because mice reached endpoint on different days, these are cross-sectional comparisons at terminal collection rather than at a common study day, and no longitudinal immune sampling was performed. Within each tumor, CD4⁺ and CD8⁺ T cells were compared for differentiation state, inhibitory receptor expression, and cytotoxic effector markers. Between-tumor comparisons evaluated immune parameters in slow- versus fast-growing tumors and, as an exploratory analysis, ulcerated versus non-ulcerated tumors.

### Statistical analysis

Data are reported as mean ± standard deviation (SD), median, and range. Tumor growth rate (k, day⁻¹) was the slope of a linear regression of log tumor volume on time, and mice were classified as fast- or slow-growing by a median split of k. Humane endpoint-free survival, time to 500 mm³, and ulceration-free survival were estimated using the Kaplan-Meier method and compared using the log-rank test; mice without an event were censored at their planned sacrifice day or last measurement. Paired CD4⁺ versus CD8⁺ immunophenotype comparisons within individual tumors were performed using the Wilcoxon signed-rank test without multiplicity correction. Between-group comparisons of slow- versus fast-growing tumors and ulcerated versus non-ulcerated tumors were performed using the Mann–Whitney U test, with Benjamini–Hochberg correction applied across the 31 immune parameters. Thirty-one flow cytometry–derived immune parameters were analyzed in **Table 2**. They comprised three classes: (i) 18 directly gated populations, including T cells, CD4⁺ T cells, CD8⁺ T cells, CD25hi regulatory T cells (Tregs), NK cells, and NKT cells, expressed as percentages of CD45.2⁺ cells; PD-1⁺Tim-3⁻, PD-1⁺Tim-3⁺, granzyme B⁺, perforin⁺, and IFN-γ⁺ cells within CD4⁺ and CD8⁺ T cells, also expressed as percentages of CD45.2⁺ cells; and CD4⁺ and CD8⁺ T cells expressed as percentages of CD3⁺ T cells. (ii) Eleven composite parameters, each calculated as the sum of gated frequencies expressed as a percentage of CD45.2⁺ cells: total PD-1⁺ (PD-1⁺Tim-3⁻ + PD-1⁺Tim-3⁺) for CD4⁺ and CD8⁺ T cells separately; combined CD4⁺ and CD8⁺ totals for total PD-1⁺, PD-1⁺Tim-3⁻, PD-1⁺Tim-3⁺, granzyme B⁺, perforin⁺, and IFN-γ⁺ cells; and effector scores (granzyme B⁺ + perforin⁺ + IFN-γ⁺) for CD4⁺ cells, CD8⁺ cells, and CD4⁺ and CD8⁺ cells combined. (iii) Two ratios: CD4⁺:CD8⁺, calculated from percentages of CD3⁺ cells, and CD8⁺:Treg, calculated from percentages of CD45.2⁺ cells. Composite parameters are sums of gate frequencies, so a cell positive for more than one marker contributes to each relevant term. Effector scores are therefore indices of cytotoxic and effector activity, not frequencies of distinct cells. Several parameters are mathematically related (for example, combined parameters include their single-lineage components), so the 31 tests are not independent. Adjusted p-values are reported as q-values. Receiver operating characteristic (ROC) analysis was used to assess the CD8⁺ effector score, with the 95% confidence interval (CI) of the area under the curve (AUC) estimated by bootstrapping (2,000 iterations) and the cutoff selected by the Youden index. Correlations were assessed using Spearman’s rank correlation. All tests were two-sided, with p < 0.05 considered significant. Analyses were performed using Python 3.11.5.

**Table 2.**
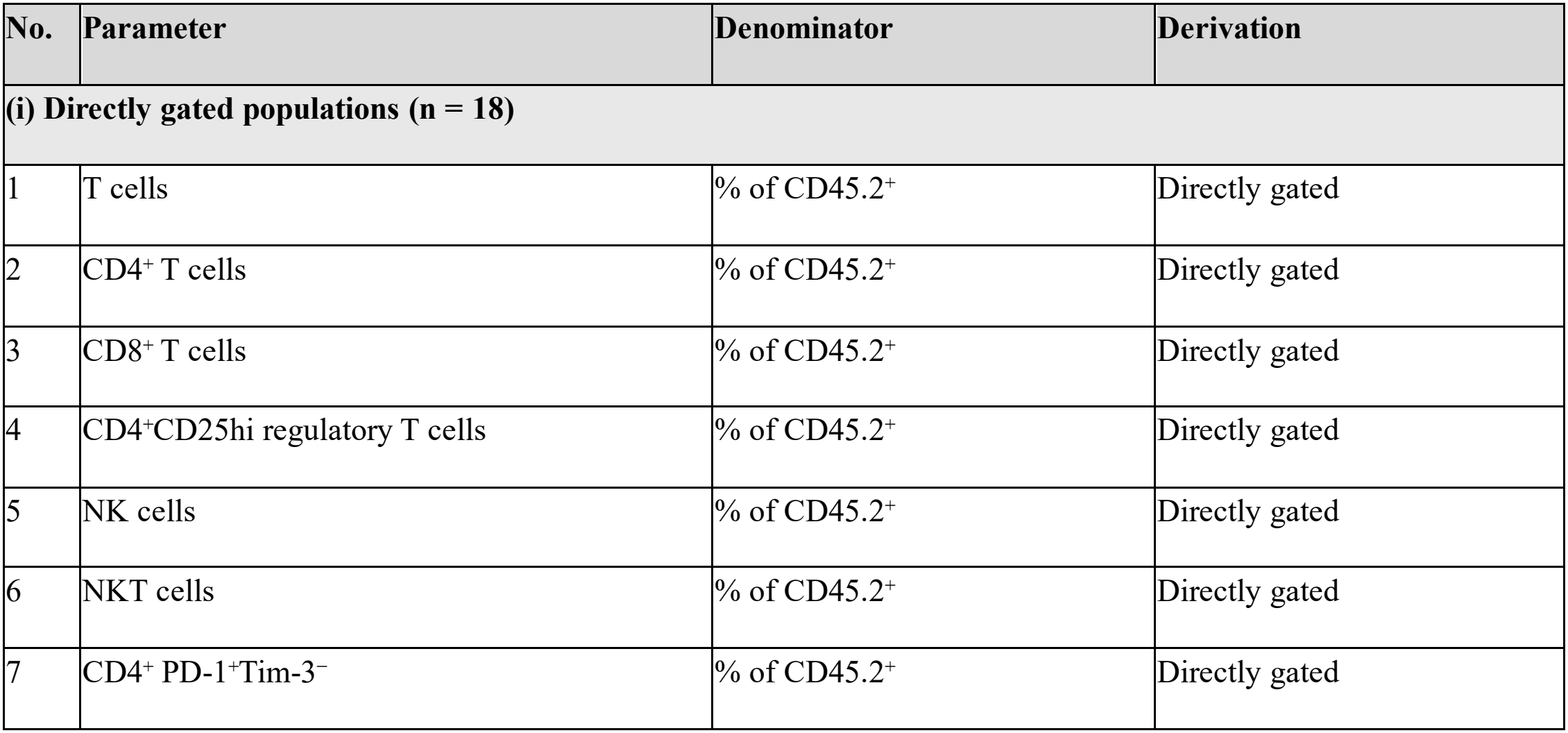
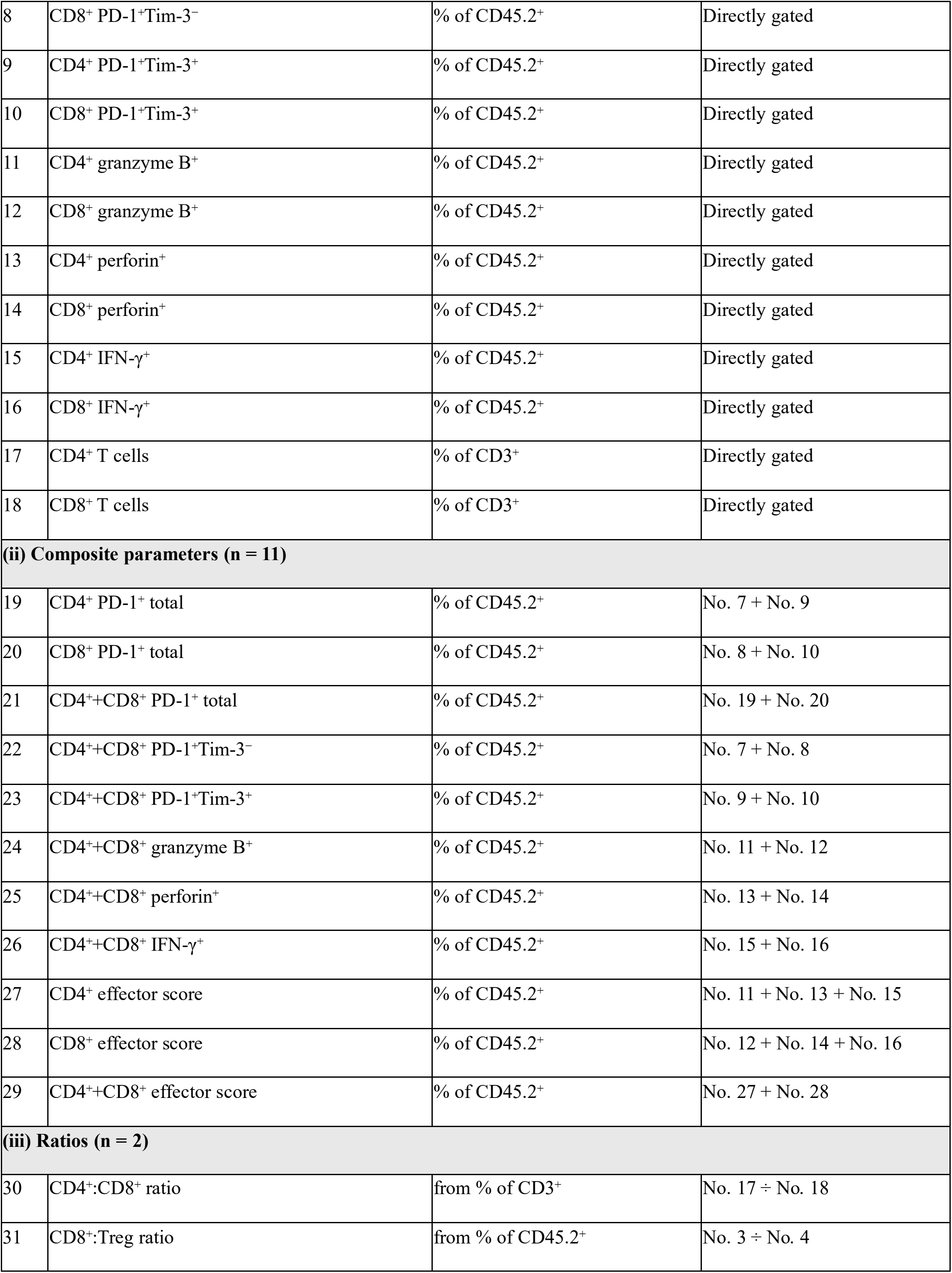
Immune parameters analyzed, with denominators and derivation (n = 31).

| **No.** | **Parameter** | **Denominator** | **Derivation** |
|---|---|---|---|
| **(i) Directly gated populations (n = 18)** |  |  |  |
| 1 | T cells | % of CD45.2<sup>+</sup> | Directly gated |
| 2 | CD4<sup>+</sup> T cells | % of CD45.2<sup>+</sup> | Directly gated |
| 3 | CD8<sup>+</sup> T cells | % of CD45.2<sup>+</sup> | Directly gated |
| 4 | CD4<sup>+</sup>CD25hi regulatory T cells | % of CD45.2<sup>+</sup> | Directly gated |
| 5 | NK cells | % of CD45.2<sup>+</sup> | Directly gated |
| 6 | NKT cells | % of CD45.2<sup>+</sup> | Directly gated |
| 7 | CD4<sup>+</sup> PD-1<sup>+</sup>Tim-3<sup>−</sup> | % of CD45.2<sup>+</sup> | Directly gated |
| 8 | CD8<sup>+</sup> PD-1<sup>+</sup>Tim-3<sup>−</sup> | % of CD45.2<sup>+</sup> | Directly gated |
| 9 | CD4<sup>+</sup> PD-1<sup>+</sup>Tim-3<sup>+</sup> | % of CD45.2<sup>+</sup> | Directly gated |
| 10 | CD8<sup>+</sup> PD-1<sup>+</sup>Tim-3<sup>+</sup> | % of CD45.2<sup>+</sup> | Directly gated |
| 11 | CD4<sup>+</sup> granzyme B<sup>+</sup> | % of CD45.2<sup>+</sup> | Directly gated |
| 12 | CD8<sup>+</sup> granzyme B<sup>+</sup> | % of CD45.2<sup>+</sup> | Directly gated |
| 13 | CD4<sup>+</sup> perforin<sup>+</sup> | % of CD45.2<sup>+</sup> | Directly gated |
| 14 | CD8<sup>+</sup> perforin<sup>+</sup> | % of CD45.2<sup>+</sup> | Directly gated |
| 15 | CD4<sup>+</sup> IFN-γ<sup>+</sup> | % of CD45.2<sup>+</sup> | Directly gated |
| 16 | CD8<sup>+</sup> IFN-γ<sup>+</sup> | % of CD45.2<sup>+</sup> | Directly gated |
| 17 | CD4<sup>+</sup> T cells | % of CD3<sup>+</sup> | Directly gated |
| 18 | CD8<sup>+</sup> T cells | % of CD3<sup>+</sup> | Directly gated |
| **(ii) Composite parameters (n = 11)** |  |  |  |
| 19 | CD4<sup>+</sup> PD-1<sup>+</sup> total | % of CD45.2<sup>+</sup> | No. 7 + No. 9 |
| 20 | CD8<sup>+</sup> PD-1<sup>+</sup> total | % of CD45.2<sup>+</sup> | No. 8 + No. 10 |
| 21 | CD4<sup>+</sup>+CD8<sup>+</sup> PD-1<sup>+</sup> total | % of CD45.2<sup>+</sup> | No. 19 + No. 20 |
| 22 | CD4<sup>+</sup>+CD8<sup>+</sup> PD-1<sup>+</sup>Tim-3<sup>−</sup> | % of CD45.2<sup>+</sup> | No. 7 + No. 8 |
| 23 | CD4<sup>+</sup>+CD8<sup>+</sup> PD-1<sup>+</sup>Tim-3<sup>+</sup> | % of CD45.2<sup>+</sup> | No. 9 + No. 10 |
| 24 | CD4<sup>+</sup>+CD8<sup>+</sup> granzyme B<sup>+</sup> | % of CD45.2<sup>+</sup> | No. 11 + No. 12 |
| 25 | CD4<sup>+</sup>+CD8<sup>+</sup> perforin<sup>+</sup> | % of CD45.2<sup>+</sup> | No. 13 + No. 14 |
| 26 | CD4<sup>+</sup>+CD8<sup>+</sup> IFN-γ<sup>+</sup> | % of CD45.2<sup>+</sup> | No. 15 + No. 16 |
| 27 | CD4<sup>+</sup> effector score | % of CD45.2<sup>+</sup> | No. 11 + No. 13 + No. 15 |
| 28 | CD8<sup>+</sup> effector score | % of CD45.2<sup>+</sup> | No. 12 + No. 14 + No. 16 |
| 29 | CD4<sup>+</sup>+CD8<sup>+</sup> effector score | % of CD45.2<sup>+</sup> | No. 27 + No. 28 |
| **(iii) Ratios (n = 2)** |  |  |  |
| 30 | CD4<sup>+</sup>:CD8<sup>+</sup> ratio | from % of CD3<sup>+</sup> | No. 17 ÷ No. 18 |
| 31 | CD8<sup>+</sup>:Treg ratio | from % of CD45.2<sup>+</sup> | No. 3 ÷ No. 4 |

## Results

### Tumor establishment and growth kinetics

All mice developed tumors, giving a tumor take of 100% in all three cohorts shown in **Table 3**. Tumors were first detected at the first scheduled caliper measurement in most mice: overall, 18 of 23 mice (78.3%) had a measurable tumor at that measurement (Group 1: 7 of 10 at Day 14; Group 2: 5 of 5 at Day 11; Group 3: 6 of 8 at Day 10). The remaining mice had measurable tumors by the next scheduled measurement.

**Table 3.**
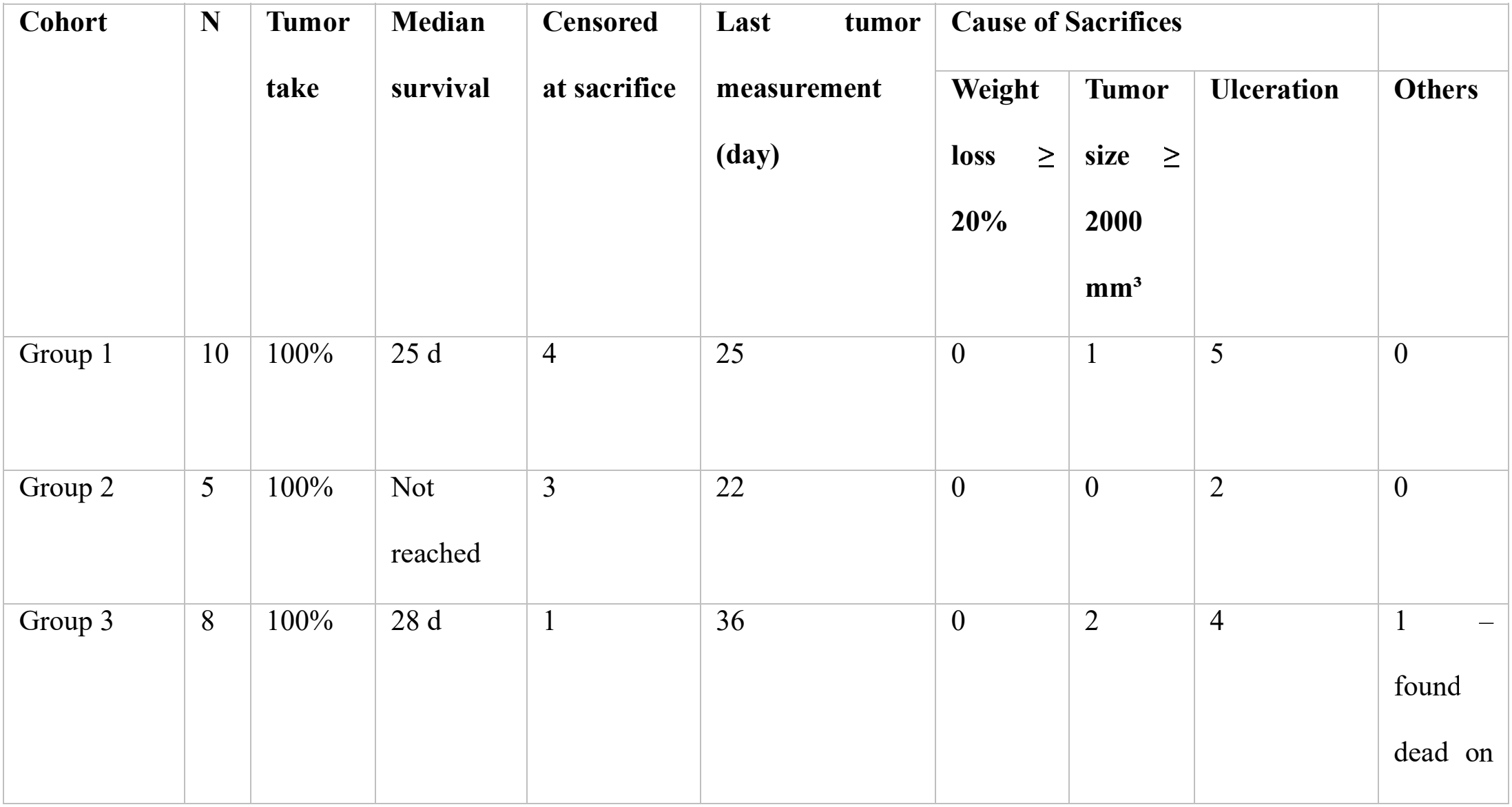
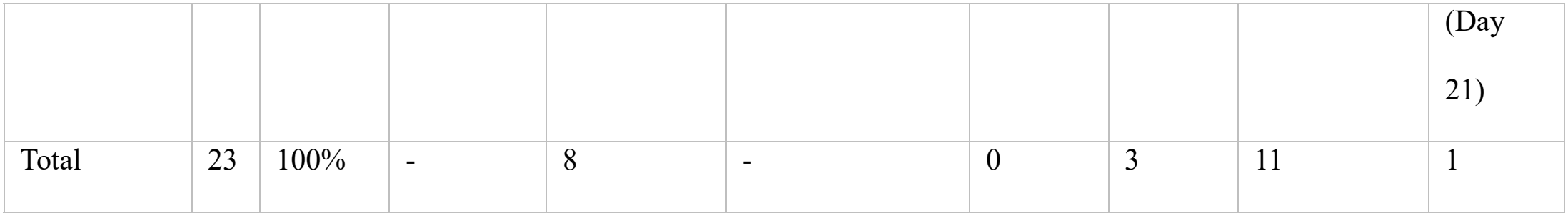
Tumor take, survival, and causes of sacrifice by cohort.

Tumor volume increased steadily in all three cohorts over their respective measurement periods (**Fig 2A)**. Mean tumor volume rose from 147.8 mm³ (Day 14) to 543.3 mm³ (Day 25) in Group 1 and from 62.3 mm³ (Day 11) to 521.7 mm³ (Day 22) in Group 2. In Group 3, which had the longest measurement window, it rose from 81.5 mm³ (Day 10) to 490.8 mm³ (Day 21), then to 1,152.5 mm³ by Day 28 and 2,868.7 mm³ by Day 36. At the closest available measurement in each cohort (Days 19–21), mean tumor volume was comparable across the three groups: 410.4 mm³ on Day 20 in Group 1, 356.3 mm³ on Day 19 in Group 2, and 490.8 mm³ on Day 21 in Group 3.

**Fig 2.**
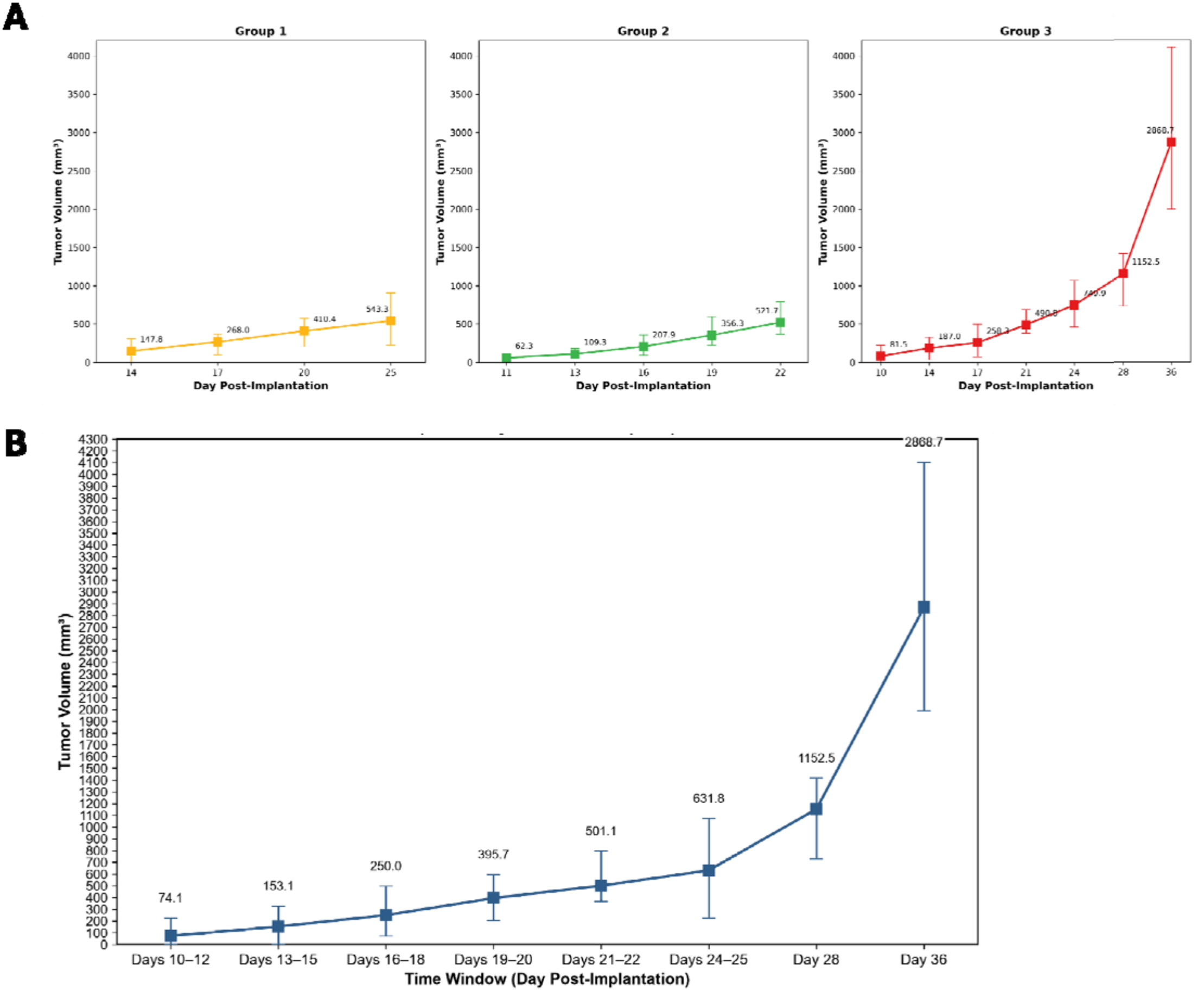
Tumor growth kinetics of subcutaneous MOC2 tumors in three independent cohorts. Mean tumor volume (mm³) over time after subcutaneous implantation of MOC2 cells: **(A)** Group 1 (n = 10), Group 2 (n = 5), Group 3 (n = 8), and **(B)** pooled tumor volume data from all three cohorts (n = 23), grouped into common time windows to account for differences in measurement schedules. Values above each point indicate the mean tumor volume; error bars represent the range (minimum–maximum). The number of mice contributing to each time point decreased as animals reached humane endpoints.

To characterize overall tumor growth kinetics independent of cohort assignment, we constructed a pooled tumor-volume trajectory by combining measurements from all three groups, binned into time windows of temporally adjacent measurement days (**Fig 2B)**. Pooled mean tumor volume increased approximately 8.5-fold from 74.1 mm³ (Days 10–12; n = 13) to 631.8 mm³ (Days 24–25; n = 14), with a relatively steady increase over this observed interval. After Day 25, only Group 3 mice remained under measurement, so later time points reflect that cohort alone; in these mice, tumor volume rose steeply to 1,152.5 mm³ at Day 28 (n = 5) and 2,868.7 mm³ at Day 36 (n = 3), approximately 39-fold above the earliest pooled value. Variability in tumor volume also widened over time: the min–max range spanned 225.3 mm³ at Days 10–12 (0.0–225.3 mm³) and 2,110.9 mm³ at Day 36 (1,992.7–4,103.6 mm³), consistent with increasing divergence in individual growth trajectories as tumors enlarged. At each time point, only mice that had not yet reached a humane endpoint were included.

### Tumor growth rate

Growth rate was calculated between each pair of consecutive measurement days for mice with measurements on both days (**Fig 3)**. In Group 1, it rose from 34.1 mm³/day (Days 14–17) to a peak of 47.5 mm³/day (Days 17–20) before declining to 26.6 mm³/day (Days 20–25). In Group 2, it increased steadily from 23.5 mm³/day (Days 11–13) to 55.1 mm³/day (Days 19–22). In Group 3, it was 26.4 mm³/day (Days 10–14) and then increased sharply to 207.8 mm³/day (Days 28–36). No statistically significant differences in the absolute growth rates were observed between groups across the overlapping measurement intervals (Mann–Whitney U test, Holm-adjusted P ≥ 0.63).

**Fig 3.**
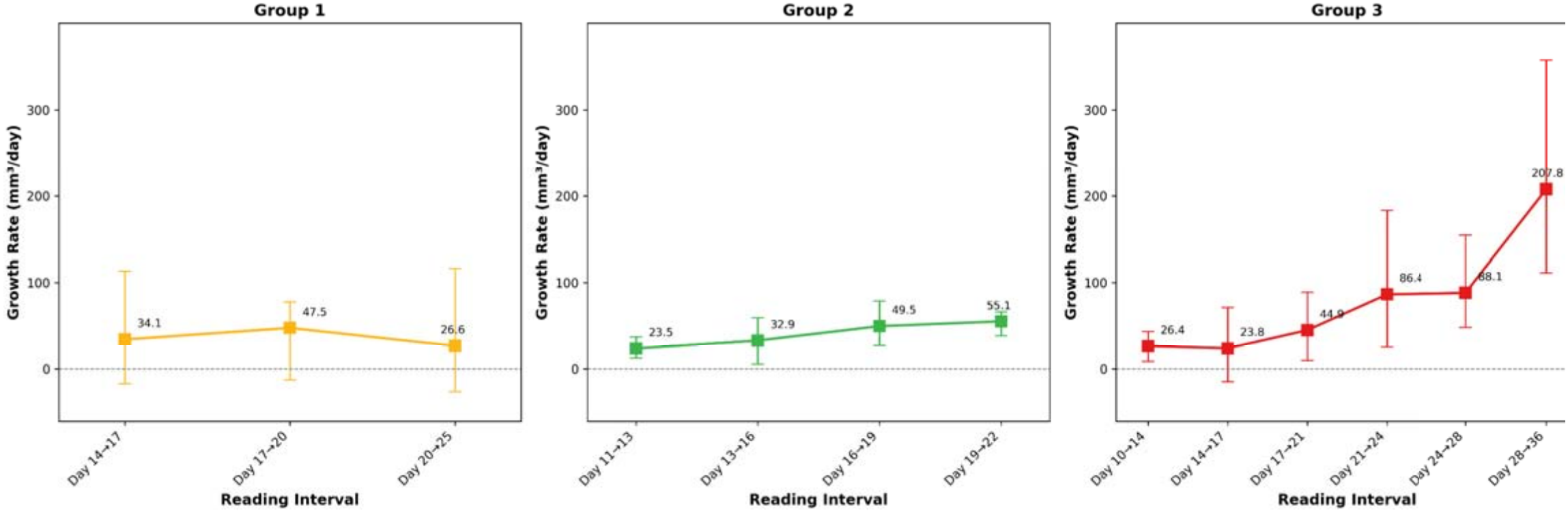
Absolute tumor growth rate between consecutive measurements in three independent cohorts. Growth rate (mm³/day) was calculated for each mouse as the change in tumor volume between consecutive measurements divided by the number of days between them and is shown for Groups 1, 2, and 3. Points show the mean growth rate for each interval, and error bars show the range (minimum to maximum) across mice. Negative values within the range reflect individual tumors whose measured volume decreased between measurements. The dashed line indicates zero growth.

### Humane endpoints, survival, and ulceration

To evaluate freedom from tumor-related morbidity, Kaplan-Meier survival analysis was performed across the three cohorts (**Fig 4)**. An event was defined as sacrifice due to ulceration, tumor volume exceeding a predefined humane endpoint (2,000 mm³), or spontaneous death. Censoring was applied as described in Methods. Across all three cohorts, ulceration was the predominant cause of endpoint, accounting for 11 of 15 total events (73.3%); the remaining four events were three tumor-volume endpoints and one spontaneous death.

**Fig 4.**
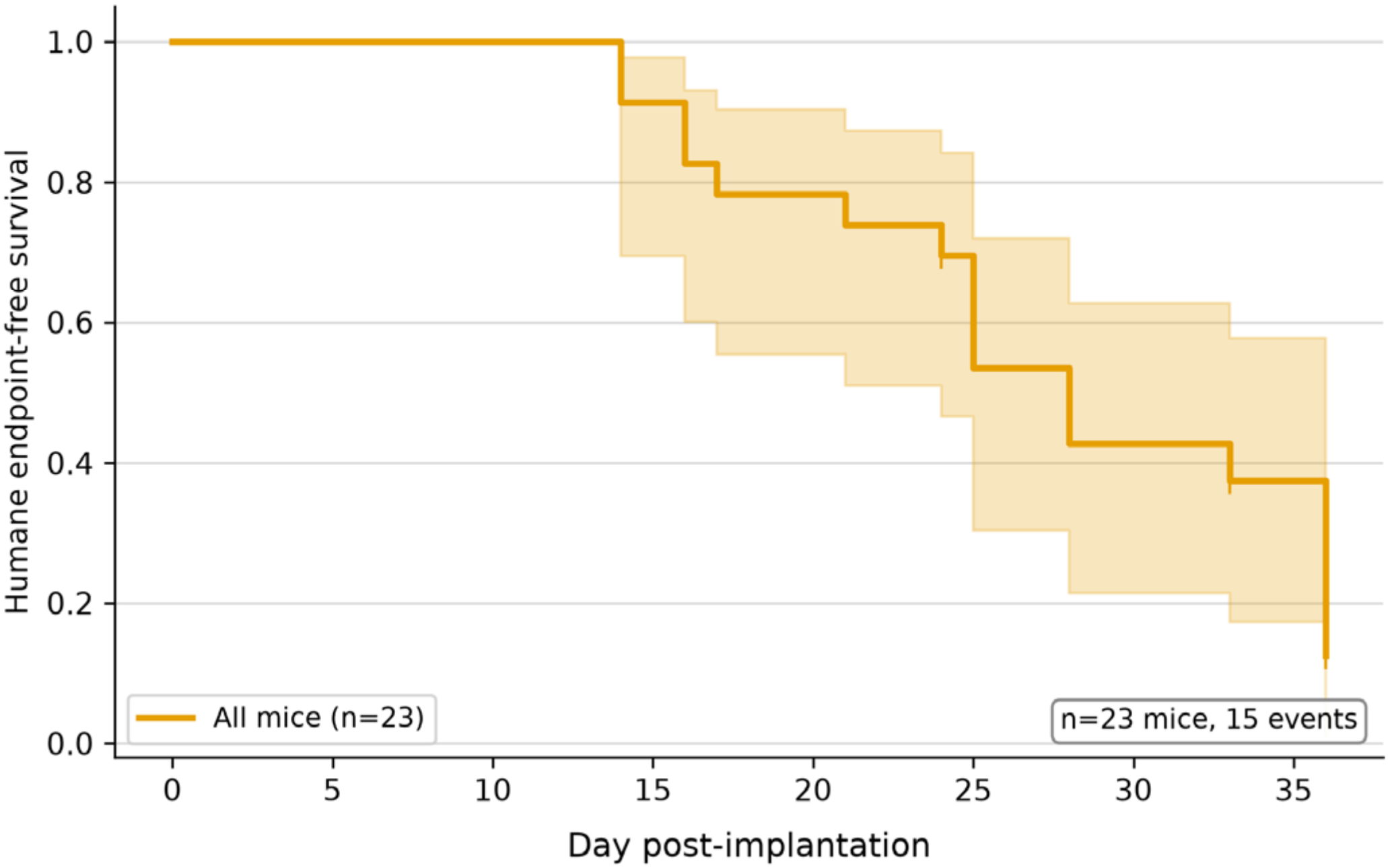
Humane endpoint-free survival of mice bearing subcutaneous MOC2 tumors. Kaplan–Meier estimate of survival free from any humane endpoint for all mice pooled (n = 23; 15 events). Shaded area, 95% confidence interval; tick marks, censored mice; the number of mice at risk is shown below the x-axis.

Six of ten Group 1 mice (60%) reached an endpoint: five due to ulceration (two on Day 14, three on Day 25) and one due to tumor volume exceeding 2,000 mm³ on Day 33. The remaining four mice were censored on Day 33, and median survival was 25 days. Two of five mice in Group 2 (40%) reached the endpoint, both due to ulceration on Day 16, with the remaining three mice censored at Day 24; median survival was not reached. Group 3 showed the highest event rate, with seven of eight mice (87.5%) reaching an endpoint: four due to ulceration (Days 17, 24, 28, and 28), two due to tumor volume exceeding 2,000 mm³ (Day 36), and one that was found dead (Day 21), with the cause of death undetermined. The remaining mouse was censored at Day 36, and median survival was 28 days.

The temporal pattern of endpoints differed among cohorts. In Group 1, endpoints clustered in two distinct waves: an early cluster at Day 14 (2 of 10 mice, 20%) and a larger cluster at Day 25 (cumulatively 5 of 10, 50%), followed by a single later, volume-driven endpoint at Day 33 (6 of 10, 60%). In Group 2, both events occurred simultaneously and early (Day 16). In Group 3, endpoints were more evenly distributed across the observation window, with the cumulative proportion of mice reaching an endpoint rising from 12.5% on Day 17 to 25% at Day 21, 37.5% at Day 24, 62.5% at Day 28, and 87.5% at Day 36. Log-rank testing showed no significant difference in morbidity-free survival across the three groups overall (p = 0.65).

Tumor volume at the time of ulceration varied substantially across events (129.9–1414.8 mm³, median 369.5 mm³; an approximately 11-fold range), indicating that ulceration in this model was not driven by a consistent absolute tumor-volume threshold.

### Mathematical modeling of tumor volume over time

To characterize longitudinal MOC2 tumor volume and estimate the time required to reach predefined tumor-volume thresholds, we compared quadratic, exponential, and log-quadratic mixed-effects models (**Fig 5**). The exponential model provided a substantially better fit than the quadratic model (AIC 1156.27 vs. 1272.90) and demonstrated improved estimation performance in leave-one-mouse-out cross-validation (median absolute error 85.7 vs. 104.5 mm³; log-scale RMSE 0.527 vs. 0.625). Although the log-quadratic model achieved a lower AIC (1149.67), it did not improve cross-validated prediction accuracy compared with the exponential model (log-scale RMSE 0.533 vs. 0.527). Therefore, the exponential model was selected to characterize the overall tumor volume trajectory.

**Fig 5.**
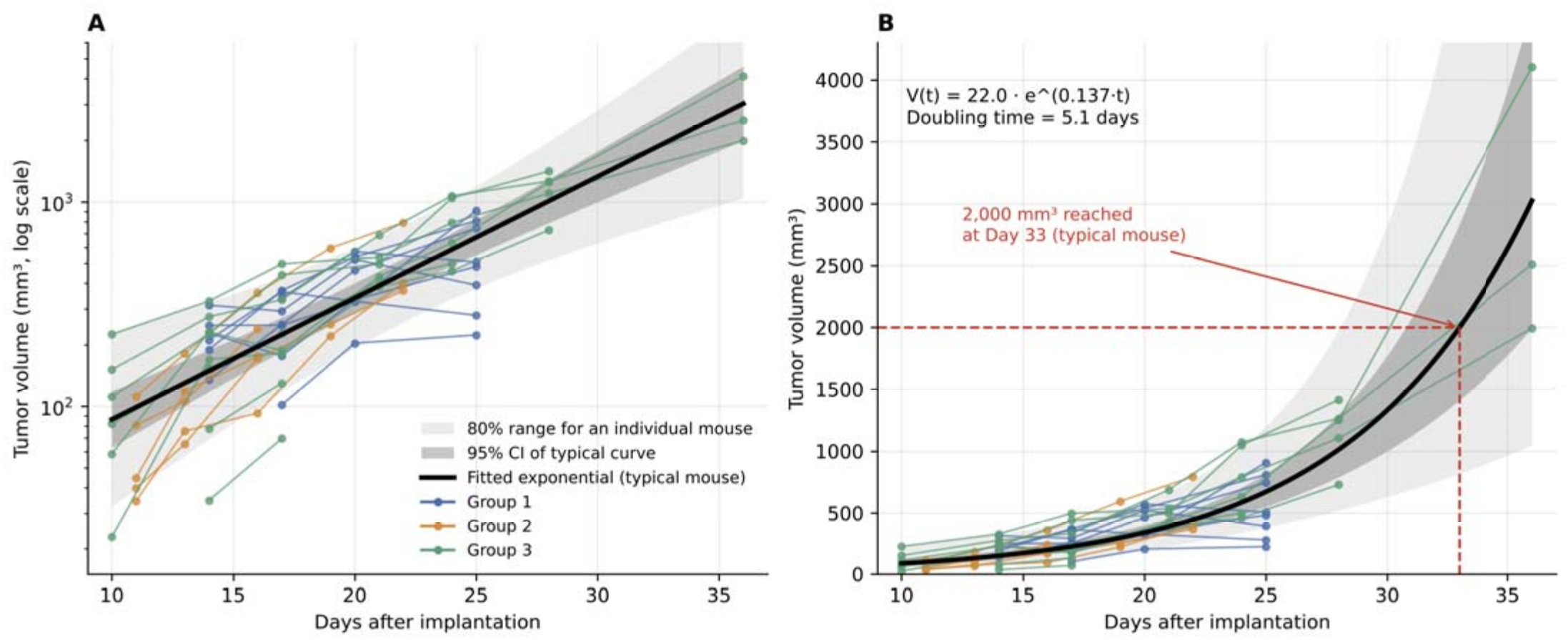
Exponential mixed-effects modeling of MOC2 tumor volume. **(A)** Longitudinal tumor-volume measurements from individual mice across three cohorts, displayed on a logarithmic scale. Colored lines represent individual mice, and the black line represents the fitted population-level exponential volume curve. **(B)** Tumor volume trajectories displayed on a linear volume scale, with dashed lines indicating the estimated intersection between the population volume curve and the predefined tumor-volume threshold of 2,000 mm³ at approximately Day 33. Dark shading represents the 95% confidence interval of the population-level curve, while light shading represents the estimated 80% range for individual mice.

The fitted population-level volume equation is *V*(*t*) = 22.0*e*^0.137*t*^, where *V*(*t*) represents tumor volume in mm³ and (*t*) represents days after implantation. The estimated tumor-volume doubling time 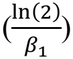 was 5.1 days (95% CI: 4.3-6.2 days). Using the fitted equation, the population-level volume curve was estimated to reach 500 mm³ at Day 22.8 (95% CI: 21.6-24.2), 1,000 mm³ at Day 27.9 (95% CI: 26.3-30.0), and 2,000 mm³ at Day 33.0 (95% CI: 30.8-36.1). Substantial variability in tumor volume was observed between individual mice and cohorts (**Fig 5A**).

To further characterize temporal differences in tumor growth, growth rates were estimated separately for the early (≤ Day 17) and late (> Day 17) observation periods. Day 17 was selected as the cutoff to provide a balanced distribution of measurements across both periods and maximize the number of mice with repeated measurements in both periods. The exponential mixed-effects model was fitted separately to each period. The estimated growth rate decreased from 0.1864 day⁻¹ during the early period to 0.0813 day⁻¹ during the late period, corresponding to an increase in tumor-volume doubling time from 3.7 to 8.5 days. Cohort-specific growth rates also differed significantly (likelihood-ratio test, p < 0.001), indicating that the pooled estimates represent growth across cohorts. The estimated growth rates, doubling times, and times to reach predefined tumor-volume thresholds are summarized in **Table 4**.

**Table 4.**
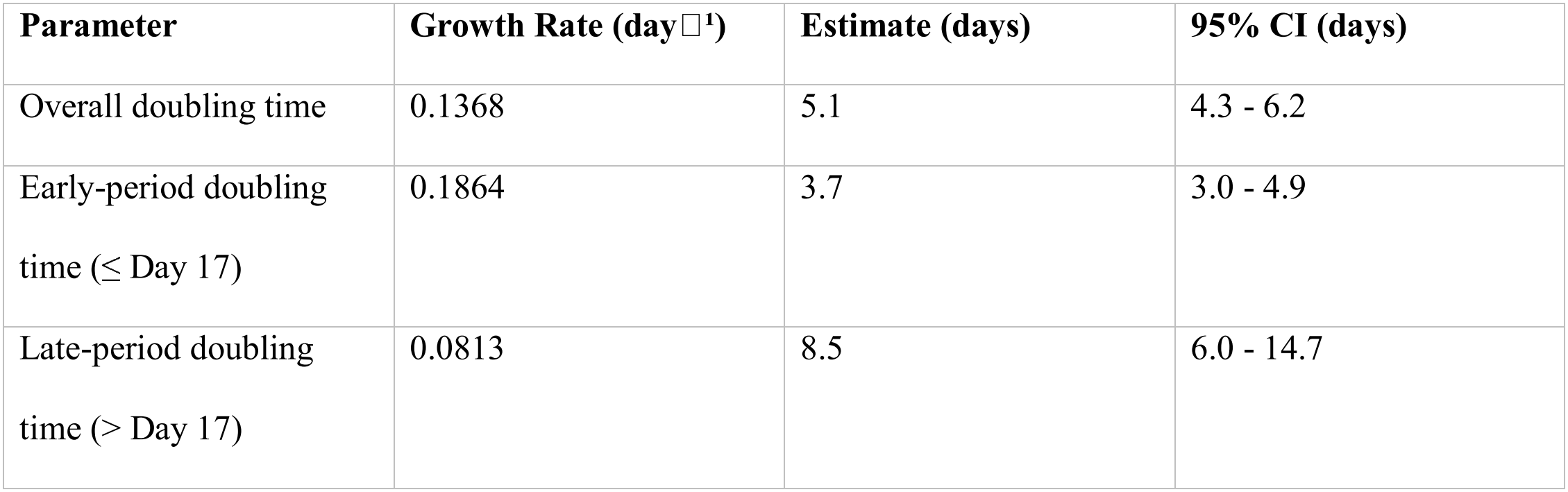
Estimated MOC2 tumor growth rates and doubling times.

| **Parameter** | **Growth Rate (day<sup>−1</sup>)** | **Estimate (days)** | **95% CI (days)** |
|---|---|---|---|
| Overall doubling time | 0.1368 | 5.1 | 4.3 - 6.2 |
| Early-period doubling time (≤ Day 17) | 0.1864 | 3.7 | 3.0 - 4.9 |
| Late-period doubling time (> Day 17) | 0.0813 | 8.5 | 6.0 - 14.7 |

### Composition of tumor-infiltrating immune cells

Flow cytometry data were available for 16 tumor-bearing mice (Group 1, n = 10 of 10; Group 2, n = 3 of 5; Group 3, n = 3 of 8). All Group 1 mice were included, whereas in Groups 2 and 3 only mice remaining in the study to the planned terminal day were profiled; tumors from the two Group 2 and five Group 3 mice removed earlier at a humane endpoint were not analyzed. T cells accounted for a median of 24.9% of CD45.2⁺ cells, with substantial variation between mice (range, 1.59-80.4%); inter-animal heterogeneity was also observed across T-cell subsets (**Fig 6A**).

**Fig 6.**
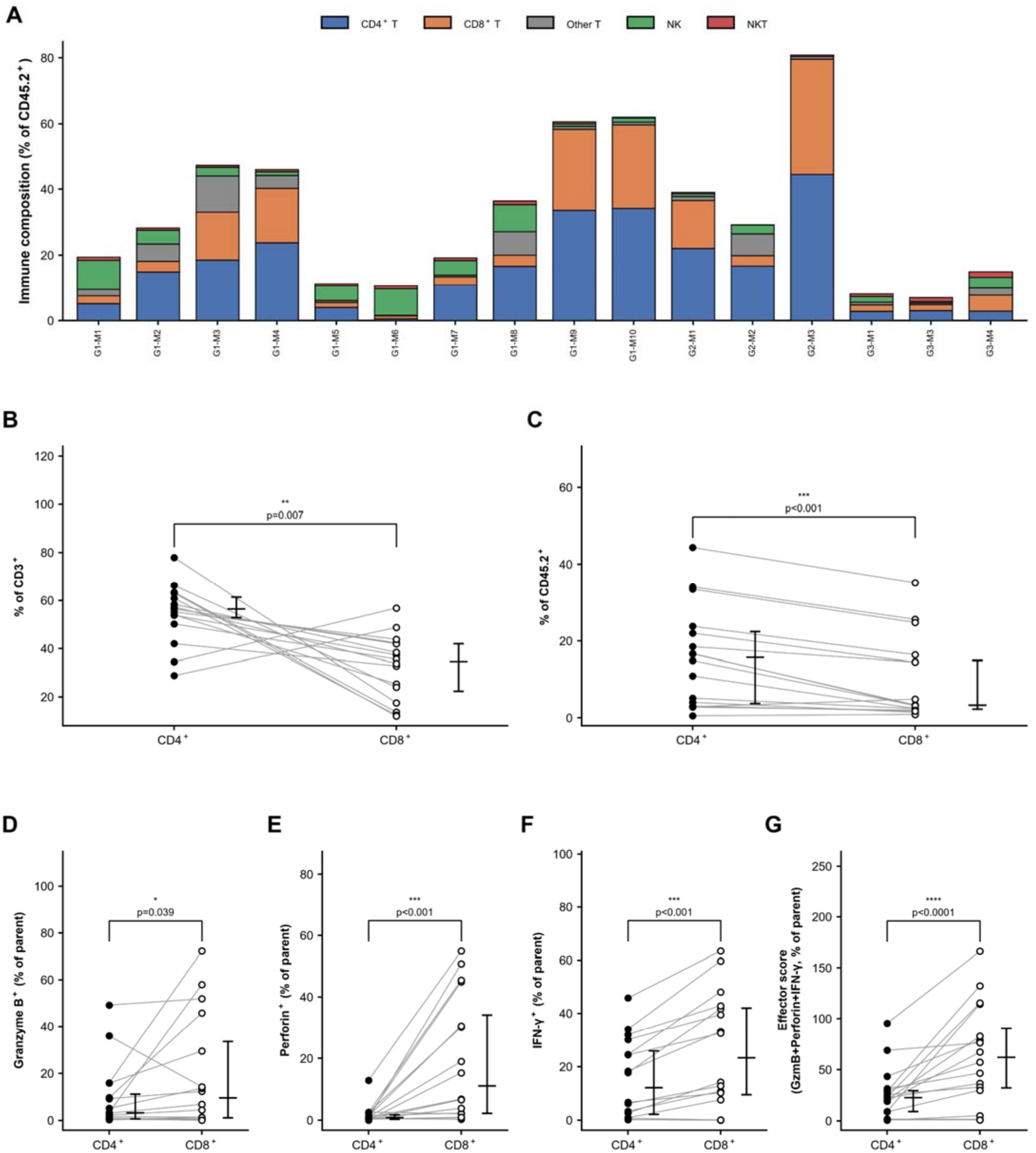
Composition and effector phenotype of tumor-infiltrating immune cells (n = 16 mice). **(A)** Frequency of CD4⁺ T cells, CD8⁺ T cells, other T cells (CD3⁺CD4⁻CD8⁻ and CD4⁺CD8⁺), NK cells (CD3⁻NKp46⁺), and NKT cells (CD3⁺NKp46⁺) among CD45.2⁺ cells in individual mice. **(B, C)** Proportion of CD4⁺ (filled circles) and CD8⁺ (open circles) T cells among **(B)** CD3⁺ T cells and **(C)** CD45.2⁺ cells in each tumor. **(D–G)** Frequency of **(D)** granzyme B⁺, **(E)** perforin⁺ and **(F)** IFN-γ⁺ cells within CD4⁺ (filled circles) and CD8⁺ (open circles) T cells, expressed as % of the parent population, and **(G)** the combined effector score, calculated as the sum of the three percentages (values can therefore exceed 100). In B–G, grey lines connect paired values from the same mouse, and the black marker beside each group shows the median (horizontal line) and interquartile range (error bars). P-values are from the two-sided Wilcoxon signed-rank test. *p < 0.05, **p < 0.01, ***p < 0.001, ****p < 0.0001.

Within the T-cell compartment, CD4⁺ cells outnumbered CD8⁺ cells (median, 56.5% vs. 34.7% of CD3⁺ cells; Wilcoxon p = 0.007); CD4⁺ cells were also more frequent than CD8⁺ cells among all immune cells (p < 0.001) (Figs 6B and 6C), yielding a median CD4:CD8 ratio of 1.48 (range, 0.59–5.26). Despite their numerical dominance, CD4⁺ T cells showed substantially lower cytotoxic/effector differentiation than did CD8⁺ cells: a significantly higher proportion of CD8⁺ cells expressed granzyme B⁺ (median, 9.6% vs. 3.2%; p = 0.039), perforin⁺ (11.1% vs. 0.9%; p < 0.001), and IFN-γ⁺ (23.4% vs. 12.2%; p < 0.001), and CD8⁺ cells had a correspondingly higher composite effector score (GzmB⁺ + perforin⁺ + IFN-γ⁺; median, 62.2% vs. 22.9% of the parent population; p < 0.0001) (**Figs 6D-6G**). In contrast, the frequencies of PD-1⁺ cells (p = 0.10) and PD-1⁺Tim-3⁺ cells (p = 0.38) did not differ. Effector-memory cells were the most frequent memory subset in both compartments (median, 41.9% of CD4⁺ T cells and 42.35% of CD8⁺ T cells).

The composition of tumor-infiltrating immune cell populations, including NK cells, NKT cells, CD4⁺ and CD8⁺ T-cell subsets, memory phenotypes, inhibitory receptor expression, and effector markers, is summarized in **Table 5**.

**Table 5.**
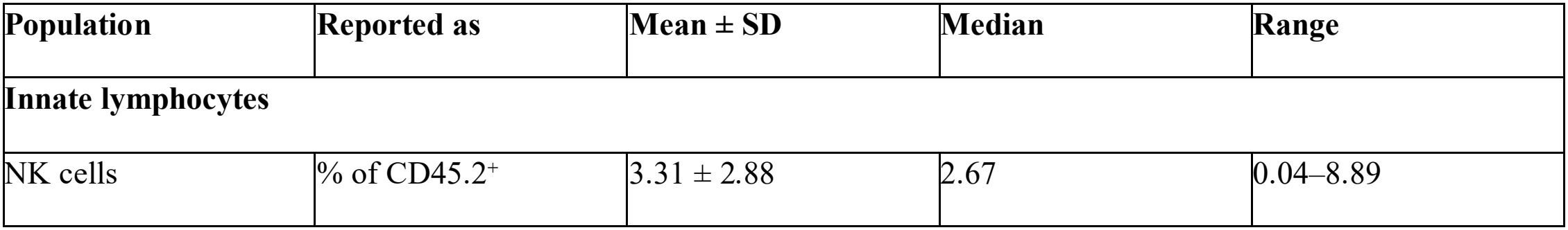
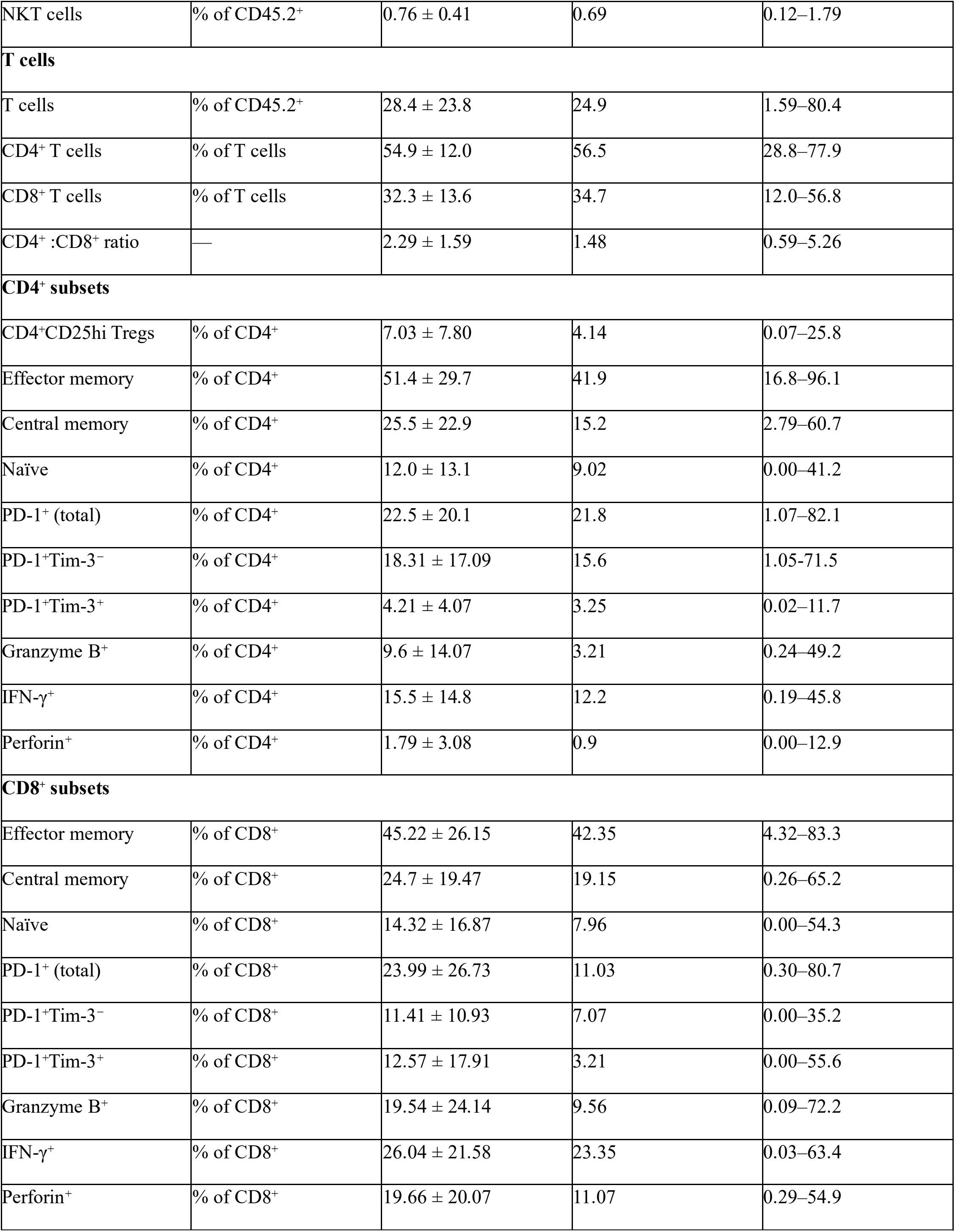
Tumor-infiltrating immune cell populations in subcutaneous MOC2 tumors (n = 16).

### Immune features associated with tumor growth

To test whether immune composition tracked tumor behavior, mice were classified as slow- or fast-growing using the median growth rate of the full cohort (21 of 23 mice; two mice had only one usable tumor measurement and were excluded from all growth-rate analyses). This threshold was then applied to the 16 flow-profiled mice, of whom 14 had a growth rate (slow growth, n = 9; fast growth, n = 5). The CD8⁺ effector score (combined frequency of granzyme B⁺, perforin⁺, and IFN-γ⁺ CD8⁺ T cells, % of CD45.2⁺ cells) was markedly lower in fast-growing tumors (Mann–Whitney U = 1, p = 0.002, q = 0.031). After Benjamini–Hochberg correction, fast-growing tumors also had lower combined CD4⁺+CD8⁺ (U = 1, p = 0.002, q = 0.031) and CD4⁺ (U = 4, p = 0.012, q = 0.041) effector scores, fewer CD8⁺ IFN-γ⁺ (U = 4, p = 0.012, q = 0.041) and combined CD4⁺+CD8⁺ perforin⁺ (U = 3, p = 0.007, q = 0.041) T cells, and lower frequencies of CD4⁺ PD-1⁺Tim-3⁺ (U = 3, p = 0.007, q = 0.041), combined CD4⁺+CD8⁺ total PD-1⁺ (including PD-1⁺Tim-3⁺), and combined CD4⁺+CD8⁺ PD-1⁺ single-positive (Tim-3⁻) T cells (U = 4, p = 0.012, q = 0.041 for both). Tregs were also less frequent in fast-growing tumors (U = 4, p = 0.012, q = 0.041) (**Fig 7**). Together, these findings indicate reduced overall T-cell activation rather than an isolated marker effect. A subsequent ROC analysis identified the CD8⁺ effector score as a good discriminator of fast-growing tumors (AUC = 0.98, 95% CI 0.87–1.00), with a cutoff of 1.8% of CD45.2⁺ cells (sensitivity 1.00, specificity 0.89; **Fig 8A**). Tumors from mice below this cutoff grew faster throughout the measurement period (**Fig 8B**) and had a higher median exponential growth rate (0.168 vs 0.087 day⁻¹; **Fig 8C**). When growth rate was analyzed as a continuous variable, it correlated inversely with several immune populations, most strongly with CD4⁺ PD-1⁺Tim-3⁺ T cells (Spearman ρ = −0.73) and the CD8⁺ effector score (ρ = −0.68).

**Fig 7.**
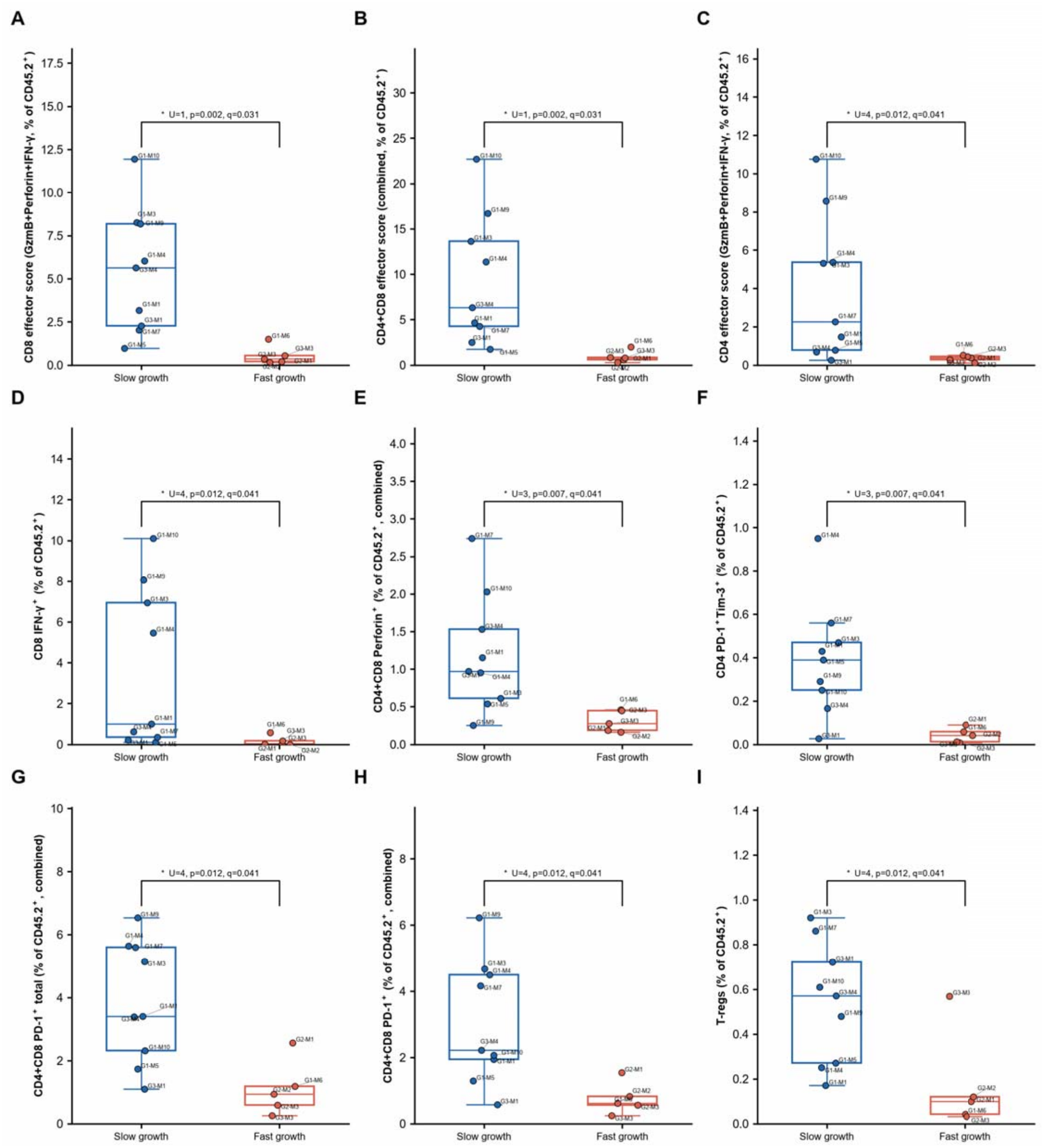
Tumor-infiltrating immune populations associated with tumor growth. Flow-profiled mice were classified as slow-growing (blue, n = 9) or fast-growing (red, n = 5) using the cohort median growth rate (n = 21). **(A)** CD8⁺ effector score, **(B)** combined CD4⁺+CD8⁺ effector score, **(C)** CD4⁺ effector score, **(D)** CD8⁺ IFN-γ⁺ cells, **(E)** combined CD4⁺+CD8⁺ perforin⁺ cells, **(F)** CD4⁺ PD-1⁺Tim-3⁺ cells, **(G)** combined CD4⁺+CD8⁺ total PD-1⁺ cells, **(H)** combined CD4⁺+CD8⁺ PD-1⁺Tim-3⁻ cells, and **(I)** Tregs, all as % of CD45.2⁺ cells. Each point represents one mouse; boxes show the median and interquartile range (IQR), and whiskers show 1.5 × IQR. Groups were compared using a two-sided Mann–Whitney U test with Benjamini–Hochberg correction across 31 parameters; *q < 0.05. These nine parameters were the only ones that remained significant after correction.

**Fig 8.**
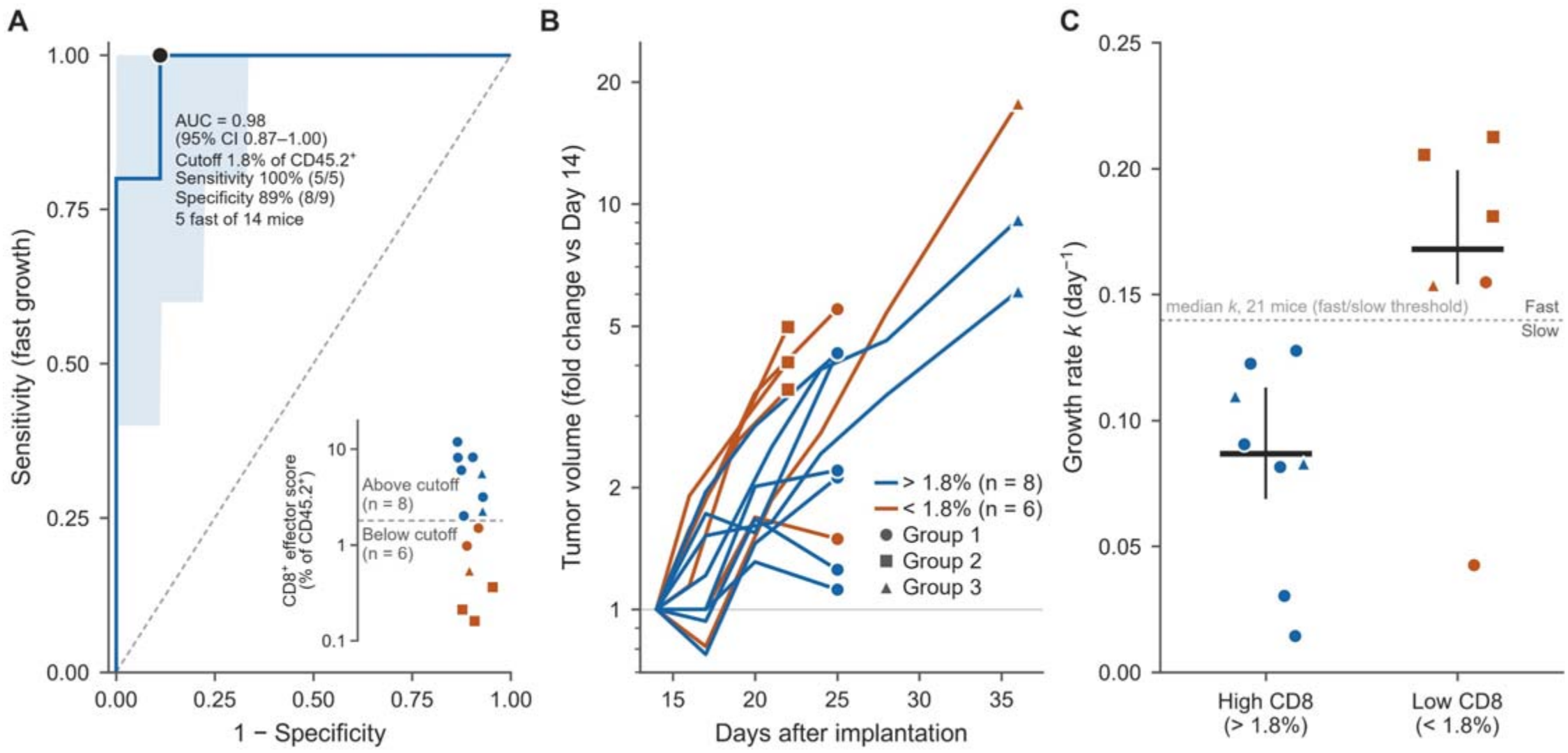
The CD8⁺ effector score discriminates fast- from slow-growing tumors. Mice with both flow cytometry and a measurable growth rate (n = 14) are grouped by CD8⁺ effector score above (blue) or below (orange) 1.8% of CD45.2⁺ cells. **(A)** ROC curve for the CD8⁺ effector score, with lower values predicting fast tumor growth (AUC = 0.98, 95% CI: 0.87–1.00). The shaded band represents the 95% confidence interval estimated using stratified bootstrapping (2,000 iterations). The circle marks the optimal cutoff selected by the Youden index (1.8% of CD45.2⁺ cells; sensitivity 100%, specificity 89%). The inset shows individual CD8⁺ effector scores relative to the cutoff (dashed line). **(B)** Tumor volume over time, normalized to each mouse’s Day 14 volume. Each line is one mouse; the final measurement is marked, with marker shape indicating cohort. **(C)** Per-mouse exponential growth rate k (bar, median; whiskers, IQR). The dashed line marks the median-k fast/slow threshold (0.14 day⁻¹, from all 21 mice with a measurable growth rate). Because the cutoff was derived from these mice, panels A and C are descriptive rather than independent validation.

In time-to-event analyses, no immune parameter was significantly associated with time to 500 mm³ after correction for multiple comparisons (Benjamini–Hochberg, 31 parameters; q ≥ 0.089 for all). Before correction, mice with below-median T-cell infiltration (< 25% of CD45.2⁺ cells) reached 500 mm³ earlier than mice with higher infiltration (log-rank χ² = 6.38, p = 0.012). The same separation was observed for CD4⁺ T cells (cutoff, 16% of CD45.2⁺ cells; χ² = 6.38, p = 0.012), whereas CD8⁺ T-cell frequency alone did not separate the groups (χ² = 3.14, p = 0.076). Mice with a below-median CD8⁺:Treg ratio (< 15) also reached 500 mm³ earlier (χ² = 8.49, p = 0.004), as did mice with an above-median CD4⁺:CD8⁺ ratio (> 1.5; χ² = 6.45, p = 0.011). Two additional parameters separated the groups before correction: combined CD4⁺+CD8⁺ IFN-γ⁺ cells (χ² = 4.83, p = 0.028) and CD8⁺ perforin⁺ cells (χ² = 4.63, p = 0.031).

### Immune features associated with ulceration

Because ulceration was the leading cause of humane endpoints (11 of 15 events), flow-profiled mice were also stratified into ulcerated (n = 5) and non-ulcerated (n = 11) groups. No immune parameter differed significantly between the groups after correction for multiple comparisons (Benjamini–Hochberg, 31 parameters; q ≥ 0.284 for all). Before correction, mice that developed ulceration had a CD4⁺-skewed T-cell compartment: CD4⁺ cells made up a higher proportion of T cells in ulcerated than in non-ulcerated mice (U = 50, p = 0.011), and ulcerated mice also had higher frequencies of CD4⁺ granzyme B⁺ (U = 47.5, p = 0.027), CD4⁺ effector (U = 47.0, p = 0.028), and CD4⁺ PD-1⁺Tim-3⁺ T cells (U = 46.0, p = 0.038). Total T-cell infiltration did not differ between the groups (median 23.4% vs 26.5% of CD45.2⁺ cells; p = 0.91), suggesting that ulceration was associated with the composition rather than the magnitude of the T-cell infiltrate. Consistent with this, ulcerated mice showed trends toward a higher CD4⁺:CD8⁺ ratio (p = 0.069), a lower CD8⁺ fraction of T cells (p = 0.090), a higher Treg frequency (p = 0.090), and a lower CD8⁺: Treg ratio (p = 0.090).

When mice were divided at the median CD4⁺ proportion of T cells (56%; high, n = 9; low, n = 7), all five ulcerations occurred in the CD4⁺-high group, giving shorter ulceration-free survival before correction (log-rank χ² = 5.98, p = 0.014). Mice with below-median total CD8⁺ PD-1⁺ T-cell frequency (< 0.71% of CD45.2⁺ cells) tended toward earlier ulceration (χ² = 3.57, p = 0.059). As for time to 500 mm³, no parameter remained significant after correction across the 31 immune parameters (q ≥ 0.339 for all).

## Discussion

This study provides an integrated baseline characterization of tumor establishment, longitudinal growth, humane endpoints, and tumor-infiltrating immune-cell composition in a subcutaneous MOC2 model established with 5 × 10⁵ cells in female C57BL/6 mice. Tumors were established in all mice, but volume varied substantially between individual animals, although cohort mean volumes were comparable during early growth. Ulceration, rather than tumor volume, was the predominant cause of early humane endpoints, and lower T-cell effector-marker scores were associated with faster tumor growth. These findings could provide a practical baseline for designing imaging, radiotherapy, and immunotherapy studies and highlight the biological heterogeneity that should be anticipated in this model.

Subcutaneous implantation of 5 × 10⁵ MOC2 cells achieved 100% tumor take across all cohorts, supporting the reliability of tumor establishment under our experimental conditions. Because only one inoculum was tested, these data do not establish that this dose is optimal relative to other inocula. Most tumors were measurable at the first scheduled caliper assessment, which occurred on Days 10-14; the reported time points therefore identify when tumors were first documented as measurable rather than the precise onset of palpable disease. The fitted exponential model estimated that tumors would reach 500, 1,000, and 2,000 mm³ at Days 22.8, 27.9, and 33.0, respectively. The model-based estimates are best used to anticipate when target volume is likely to be reached and to schedule the experiment accordingly. Because individual mice differed substantially in both growth rate and immune composition, study designs that use each animal as its own reference, such as paired pre- and post-treatment imaging, may help distinguish treatment-related change from baseline inter-animal variability more effectively than between-group comparisons alone.

In our dataset, the exponential mixed-effects model provided a substantially better fit than the quadratic model and predictive performance comparable to that of the more complex log-quadratic model in leave-one-mouse-out cross-validation. Giangreco *et al*. [25] likewise applied an exponential growth model to MOC2, reporting a fit of R² = 0.91 in a cohort of 10 mice. The selected exponential model yielded an estimated tumor-volume doubling time of 5.1 days, providing a quantitative reference for planning imaging and treatment time points in future MOC2 experiments.

Mean tumor volume at the closest available measurement in each cohort was comparable across the three groups, and absolute growth rates did not differ significantly between cohorts over overlapping measurement intervals. The numerical differences in absolute growth rates may reflect inter-animal variability, differences in measurement schedules, and the decreasing number of mice contributing to later measurements. The similar mean tumor volumes observed across independent cohorts suggest that a common treatment-initiation window may be feasible at this inoculum. However, variability between individual mice remained substantial. Tumor volume estimates from one experiment may therefore not be directly applicable to another; treatment studies should include concurrent untreated controls and randomize mice by tumor volume. In addition, mice reaching humane endpoints no longer contributed measurements, and after Day 25 only Group 3 remained under follow-up. The late portion of the pooled curve, including the estimated time to 2,000 mm³, reflects a changing and selectively retained population rather than the uninterrupted natural history of the original cohort. The fitted population-level curve should consequently be interpreted as an exploratory estimate of average volume rather than a precise estimate for individual mice or a prospective forecast of humane-endpoint timing.

Comparison with published flank MOC2 studies placed our volume trajectories within the broad range reported for inocula from 1 × 10⁵ to 5 × 10⁶ cells (**Fig 9**). Our tumors were generally larger than those established by Cash *et al*. and Tran *et al*. with 1 × 10⁵ cells and smaller than those established by Xie *et al*. with 5 × 10⁶ cells at overlapping time points, whereas volume was comparable to, and at Day 19 slightly greater than, that reported by Zolkind *et al*. with 1 × 10⁶ cells. Our volumes therefore fell between those reported with lower and higher inocula, broadly consistent with the intermediate dose used here, although comparable volume at twice the inoculum indicates that dose is not the only determinant.

**Fig 9.**
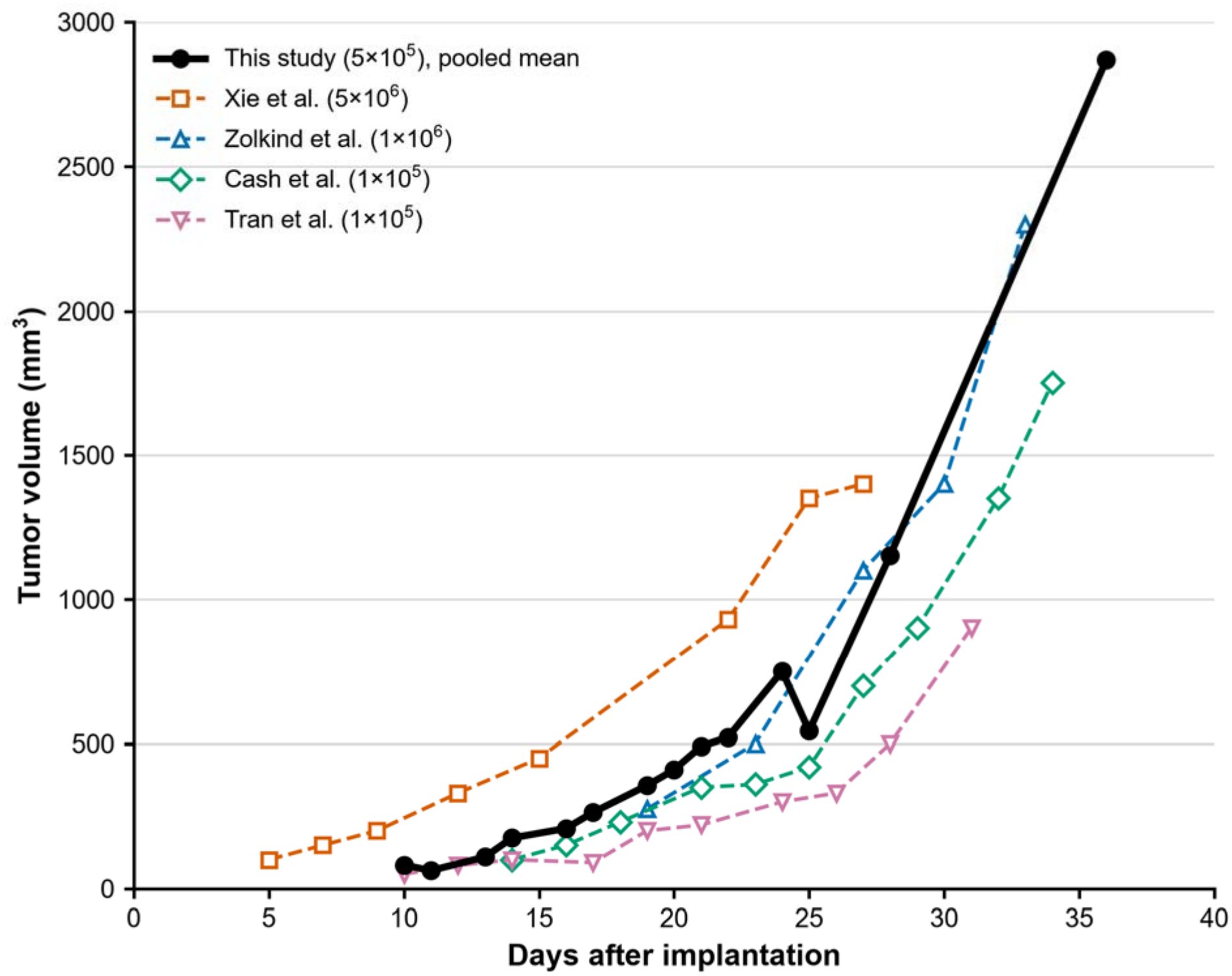
Tumor volume in this study compared with published flank MOC2 studies. Mean tumor volume is plotted against days after implantation. The black line shows mean tumor volume pooled across the three cohorts of this study. Dashed lines show values from published studies of flank MOC2 tumors, with the inoculum used in each study indicated. Because measurement schedules differed between cohorts and mice were removed on reaching humane endpoints, each time point represents a different subset of animals; the apparent decrease between Days 24 and 25 reflects this change in composition (Day 24, n = 6; Day 25, n = 8 from a different cohort) rather than tumor regression.

The relationship between implantation site and tumor behavior remains incompletely resolved. Similar volumes and kinetics have been reported for flank and orthotopic MOC2 tumors [5,11], whereas direct comparisons have shown that implantation site can alter the growth [15] and immune characteristics of MOC2 tumors [6]. In the ROC1 model, tumor volume was similar between sites, but the immune composition of tumors and tumor-draining lymph nodes differed [26]. Immune findings from flank tumors should therefore not be assumed to apply directly to orthotopic disease. Accelerated growth after approximately Days 23–26 was also apparent in several datasets, including our own. These comparisons are descriptive because published values were estimated from figures, few measurement days matched exactly, and comparator datasets did not report variance. They are compatible with higher inocula shortening the time to large tumors, but the limited number of studies and differences in experimental conditions do not establish a dose-response relationship. A further consideration is the variation in tumor size reporting across the MOC2 literature. Judd *et al*. [8,11] reported the average of the two largest diameters rather than a calculated volume, which cannot be converted to a volume for direct comparison. Parikh *et al*. [13] used bilateral tumor implantation, representing a methodological difference that should be considered when comparing growth kinetics between studies. Parikh *et al*. [13], Tran *et al*. [14], Xie *et al*. [27], and Cash *et al.* [16] likewise did not specify the formula used to calculate tumor volume, making direct volumetric comparisons less straightforward. Zolkind *et al*. [17] were a notable exception, explicitly reporting the formula (L × W²)/2. For example, the formula used in this study yields approximately 5% higher volumes than the formula used by Zolkind *et al*. for round tumors and up to approximately 50% higher volumes for elongated tumors. Standardized reporting of inoculum, raw caliper dimensions, measurement schedule, and volume formula would improve comparability across MOC2 studies.

Measurement precision also affects individual trajectories. Small decreases in measured volume occurred in seven intervals in six mice and were followed by continued growth. Because caliper-derived tumor volume scales approximately with the cube of tumor size, small changes in the measured dimensions can produce relatively large changes in calculated volume; for a 12 × 12 mm tumor, a 0.5 mm decrease in each dimension reduces calculated volume by approximately 12%. Such decreases may reflect measurement variability, differences in tumor shape or orientation, or compressibility of the tumor, and should therefore not be interpreted as treatment responses. Response criteria in treatment studies should exceed this baseline measurement variability.

Ulceration, rather than the volume limit, was the leading cause of humane endpoint, and tumor volume at ulceration varied widely, indicating that ulceration was not governed by a consistent volume threshold. Planning a study around the modeled time to 2,000 mm³ may therefore overestimate the usable observation period; group sizes should allow for earlier losses due to ulceration, and the observed median endpoint-free survival indicates that primary readouts may need to be scheduled earlier in the observation period. Ulceration is a recognized welfare concern and cause of early study removal in subcutaneous rodent tumor models [28], yet the studies used for comparison here did not consistently report the number of mice removed before the end of follow-up or the reasons for removal, underscoring the value of reporting animals at risk and cause of endpoint. The study did not examine mechanisms of ulceration, and all ulcerated mice with flow-cytometry data were from Group 1, so ulceration and cohort could not be separated.

The immune analysis revealed marked inter-animal heterogeneity, with total T-cell frequency ranging from 1.59% to 80.4% of CD45.2⁺ cells. Although MOC2 is generally described as poorly immunogenic and immunosuppressive [7], this heterogeneity indicates that individual tumors are not uniformly immune-cold and suggests that baseline variation in immune composition may be comparable to, or exceed, treatment-related effects in small studies. Within the T-cell compartment, CD4⁺ cells were numerically predominant, whereas CD8⁺ cells had higher frequencies of granzyme B⁺, perforin⁺, and IFN-γ⁺ cells and a higher composite effector-marker score. Numerical predominance and effector-marker expression therefore describe different dimensions of the infiltrate: CD4⁺ abundance does not imply functional dominance, and CD8⁺ frequency alone does not capture cytotoxic potential. These measurements represent relative frequencies within CD45-enriched suspensions rather than absolute immune-cell densities or spatial localization. Effector-marker positivity also does not establish tumor-cell killing, and because each marker was quantified separately, the data do not demonstrate co-expression within individual cells.

The principal immune finding was the association between lower T-cell effector-marker expression and faster tumor growth. Fast-growing tumors had lower CD8⁺, CD4⁺, and combined effector scores after Benjamini–Hochberg correction, and several individual effector measures were also lower. Growth rate correlated inversely with the CD8⁺ effector score and with CD4⁺ PD-1⁺Tim-3⁺ frequency, supporting the group-level comparison. This pattern is consistent with a weaker effector-associated T-cell profile in more rapidly progressing tumors and parallels the association between cytotoxic T-cell infiltration and favorable outcomes in human HNSCC [9,10]. However, immune phenotyping was performed at tumor collection, after growth trajectories had occurred. The data therefore cannot determine whether the immune profile influenced growth, whether rapid progression altered the immune profile, or whether both reflected another factor. Differences in collection day, tumor burden, cohort, and endpoint status may also have contributed. Because the scores were expressed relative to CD45.2⁺ cells, lower values may reflect fewer T cells, lower marker positivity within T cells, or both.

To test whether this pattern has a counterpart in human disease, we examined nine immune-associated gene signatures corresponding to the parameters associated with tumor growth rate in our model, using the HNSCC cohort from The Cancer Genome Atlas (n = 515–516) [29] stratified by median expression. All nine signatures showed hazard ratios (HR) below 1 for overall survival when comparing high versus low expression (HR = 0.74–0.81), with the lowest nominal p-value observed for the CD8-associated effector signature (*CD8A*, *CD8B*, *IFNG*, *GZMB*, *PRF1*; HR = 0.74, 95% CI: 0.56–0.96, p = 0.025). This signature represents a transcriptomic approximation of the CD8⁺ effector score used here. However, no signature remained significant after Benjamini–Hochberg correction across the nine signatures (q ≥ 0.073), and no significant associations were observed with progression-free interval. These findings provide exploratory translational context, although several signatures share constituent genes and are therefore not independent. Furthermore, direct comparisons are limited by differences between bulk gene expression and flow cytometry-derived immune cell phenotypes.

The lower Treg and PD-1/Tim-3 frequencies in fast-growing tumors should also be interpreted cautiously. Although Tregs can suppress antitumor immune responses [30], frequency alone does not establish their functional suppressive activity or protective role in this model. Similarly, antigen-driven activation can induce PD-1 and Tim-3 expression, and PD-1⁺ T cells encompass functionally heterogeneous populations rather than exclusively exhausted cells [31]. While the CD8⁺ effector score discriminated fast- from slow-growing tumors (AUC of 0.98), these exploratory findings were based on only 14 mice (five fast-growing), with the cutoff derived and evaluated in the same dataset. The score also sums marker-positive frequencies, counting the same cell more than once; it is therefore neither a measure of unique functional CD8⁺ cells nor of polyfunctionality. No immune parameter remained significantly associated with time to 500 mm³ or ulceration after multiple-comparison correction, and because these endpoints are distinct from growth-rate classification, evidence for one does not extend to the others. The unadjusted associations should accordingly be considered hypothesis-generating, and independent validation with a prespecified score and cutoff in an independent cohort is required.

The strengths of this study include three independent cohorts established at two institutions, which allowed between-experiment and between-site variability to be assessed rather than assumed; integration of growth, endpoint, and immune data in the same animals; explicit recording of the cause of each humane endpoint; cross-validated volume modeling; and correction for multiple comparisons across the immune panel. Only female mice were used to maintain consistency with the reported sex of origin of the MOC2 cell line and to standardize host sex across experiments (see Methods).

Several limitations should also be considered. The study used a single inoculum and a subcutaneous site, so the findings should not be assumed to apply directly to other inocula or to orthotopic models. Cohorts differed in size, measurement schedule, and duration of follow-up, and longitudinal measurements were unavailable after humane endpoints. The immune analysis was based on a small sample and was performed at tumor collection, limiting causal interpretation. Profiling was also not uniform across cohorts: in Groups 2 and 3 only tumors from mice remaining on study to the planned terminal day were analyzed, so early-endpoint tumors are represented only by Group 1 and comparisons involving ulceration rest entirely on that cohort. Immune profiling was limited to relative lymphocyte frequencies and did not include myeloid-cell characterization, absolute cell counts, spatial analysis, or functional assays.

Despite these limitations, this study establishes a practical baseline for future MOC2-based investigations. Reliable tumor take, quantified volume heterogeneity, and documented immune variability provide reference points for planning enrollment criteria, imaging time points, and immune-analysis schedules. Future studies should validate the CD8⁺ effector score and the CD4⁺:CD8⁺ ratio in independent cohorts using prespecified cutoffs and matched sampling conditions. Incorporating absolute immune-cell quantification, myeloid-cell phenotyping, spatial profiling, and functional assays would clarify whether the observed differences reflect altered T-cell function, altered infiltration, or both. Longitudinal sampling at matched tumor volumes or time points, before ulceration, would help distinguish immune features that precede rapid growth from those arising secondary to progression. Such studies would strengthen the utility of the MOC2 model for preclinical evaluation of radiotherapy, immunotherapy, and combined treatment strategies.

## Conclusion

Subcutaneous implantation of 5 × 10⁵ MOC2 cells in female C57BL/6 mice resulted in 100% tumor take, and tumor volume increased exponentially over time, with an estimated doubling time of 5.1 days and estimated times to reach 500, 1,000, and 2,000 mm³ of approximately 23, 28, and 33 days, respectively, although growth rates differed significantly among independent cohorts. Ulceration, rather than a fixed tumor volume, was the predominant cause of humane endpoints and should be monitored independently. Tumors contained a heterogeneous T-cell infiltrate, and fast-growing tumors showed lower CD8⁺ effector-marker scores, which discriminated fast- from slow-growing tumors in this exploratory analysis. Because implantation site can influence MOC tumor growth and immune composition, flank-derived immune findings should not be assumed to apply directly to orthotopic disease. Together, these data provide a practical baseline for planning treatment studies in this model, including enrollment by individual tumor volume rather than by a fixed day after implantation, and for prospective validation of effector-associated T-cell features as early indicators of tumor behavior.

## Abbreviations

AIC: Akaike information criterion
AUC: area under the curve
CI: confidence interval
DMEM: Dulbecco’s modified Eagle medium
HNSCC: head and neck squamous cell carcinoma
IACUC: Institutional Animal Care and Use Committee
IFN-γ: interferon gamma
IMDM: Iscove’s modified Dulbecco’s medium
IQR: interquartile range
MDSC: myeloid-derived suppressor cell
MOC: mouse oral carcinoma
NK: natural killer
NKT: natural killer T cell
PBS: phosphate-buffered saline
PD-1: programmed cell death protein 1
RMSE: root mean squared error
ROC: receiver operating characteristic
RT: radiation therapy
SD: standard deviation
Tim-3: T-cell immunoglobulin and mucin domain-containing protein 3
TIL: tumor-infiltrating lymphocyte
TME: tumor microenvironment
Treg: regulatory T cell

## Ethical approval

All animal procedures were approved by the Institutional Animal Care and Use Committees of Indiana University (protocol #25108) and Purdue University (protocol #2203002258) and conducted in accordance with the National Institutes of Health guidelines.

## Consent for publication

Not applicable

## Consent for participants

Not applicable

## Author Contributions

W.M.A. and O.M.O. jointly conceptualized and designed the study and contributed to manuscript revision. W.M.A. contributed to cell culture and tumor measurements, performed the formal analysis, and wrote the original manuscript draft. R.B. contributed to the mathematical modeling and drafting of the corresponding section. L.A. provided methodological input and assisted in supervising animal procedures. J.X. and K.E.W. performed cell culture, animal handling, tumor measurements, and flow cytometry; K.E.W. also contributed to drafting the relevant Methods subsections. T.K. contributed to cell culture, animal handling, and tumor measurements. M.L.S. provided laboratory resources and technical expertise. O.M.O. acquired funding and provided overall supervision. All authors reviewed and approved the final manuscript for submission.

## Acknowledgments

The authors have nothing to report on.

## Data Availability

The data supporting the findings of this study are available from the corresponding author upon reasonable request.

